# Revisiting the global phylogeography of Black-tailed Godwits *Limosa limosa*, with a new hypothesis for the origin of the *islandica* subspecies

**DOI:** 10.64898/2026.12.06.771701

**Authors:** Jesse R. Conklin, Yvonne I. Verkuil, Margaux J.M. Lefebvre, Loїc Talignani, José A. Alves, Chris J. Hassell, Jos C.E.W. Hooijmeijer, Frédéric Robin, Pavel S. Tomkovich, Theunis Piersma, Michaël C. Fontaine

## Abstract

We explored population genetic structure and phylogeography of Black-tailed Godwits (*Limosa limosa*), to understand the evolutionary history of four global subspecies. In particular, we tested the hypothesis that the strong genetic distinctiveness of one subspecies, *L. l. islandica*, resulted from rapid drift in a small founder population after post-glacial colonization of their Iceland breeding range in the last ca. 10,000 years. We used nextRAD sequencing to identify genome-wide single-nucleotide polymorphisms in 145 individuals representing all four subspecies, and explored structure and admixture among populations using Principal Component Analysis, ADMIXTURE and TreeMix. We compared hypothesized evolutionary scenarios using Approximate Bayesian Computation and reconstructed historical changes in effective population sizes using GONE. While confirming the recognition of the four subspecies, we identified ambiguity in the geographic overlap of the east Asian subspecies *L. l. bohaii* and *melanuroides*, and detected previously unrecognized structure along the East Asian–Australasian Flyway. Our evolutionary reconstruction showed that *L. l. islandica* represented one of three historical lineages that survived the Last Glacial Maximum, after which admixture across the Palearctic gave rise to the three present-day mainland subspecies. This suggests that *L. l. islandica* differentiated through a long period of isolation, rather than a recent founder effect, and likely existed in mainland Europe long before the de-glaciation and colonization of Iceland.

## 1 INTRODUCTION

Geographic barriers and climatic history are two primary drivers of present-day distributions of genetic diversity. For example, colonization of islands tends to generate barriers to gene flow, promoting differentiation and speciation, even in taxa with high dispersal capabilities, such as birds (Warren et al., 2015). If preferred habitats are disjunct and relatively uncommon in the landscape, even mainland populations may exist in ecological ‘islands’ that similarly promote isolation and differentiation (Suárez et al., 2022; Waters et al., 2020). Particularly in geographic regions strongly influenced by climatic oscillations (e.g. Pleistocene glaciations; Hewitt, 1996), current patterns of genetic variation may reveal the recent history of colonization and differentiation (i.e. phylogeography; McGaughran et al., 2022) and provide insights regarding resilience to large-scale ecological perturbations.

In migratory sandpipers (family Scolopacidae), the degree of sub-specific population structure generally varies with differences in breeding latitude and non-breeding ecology. Broadly, sandpiper species breeding at lower (temperate-subarctic) latitudes tend to use more continuous, inland habitats in the non-breeding season, and those breeding at higher (subarctic-arctic) latitudes tend to be restricted to coastal, intertidal non-breeding habitats (Piersma, 2003). Species in the former group tend to be genetically monotypic, exhibit low geographic variation in morphology, and migrate along broad, inland routes that promote population mixing; examples include Ruff (*Calidris pugnax*; Verkuil et al., 2012), Temminck’s Stint (*Calidris temminckii*; Rönkä et al., 2012), Common Sandpiper (*Actitis hypoleucos*; Hung et al., 2013) and Common Redshank (*Tringa totanus*; Tan et al., 2026). Conversely, coastal species typically migrate along discrete flyways, many of which have only emerged since high-latitude breeding areas became available after the Last Glacial Maximum (LGM; ca. 20,000 ybp), and often contain multiple subspecies based on clear genetic and morphological differences; examples include Red Knot (*Calidris canutus*; Conklin et al., 2022), Dunlin (*Calidris alpina*; Wenink et al., 1996), and Bar-tailed Godwit (*Limosa lapponica*; Conklin et al., 2024).

On this ecological continuum, the Black-tailed Godwit (*Limosa limosa*) is unusual, in that its Palearctic distribution (Figure 1) includes both inland/temperate and coastal/arctic patterns of population structure. The nominate subspecies (*L. l. limosa*) breeds on wet moorlands, peat bogs, and natural and agricultural grasslands across a largely continuous temperate (ca. 42–60°N) range stretching from France to eastern Kazakhstan. This subspecies spends the boreal winter primarily on inland freshwater wetlands, including rice fields, in southern Europe, central Africa, the Middle East, and the Indian subcontinent. By contrast, breeding ranges of the other three recognized subspecies are isolated and discontinuous, and these populations mostly occupy coastal wetlands in the non-breeding season. The *islandica* subspecies breeds in Iceland and migrates to western Europe, co-occurring with *limosa* at some non-breeding sites in Iberia (Alves et al., 2010; Lopes et al., 2013). Both *melanuroides* and *bohaii* migrate along the East Asian-Australasian Flyway, the former generally breeding at latitudes 45– 60°N from Mongolia to Kamchatka, and the latter at latitudes 60–68°N in northern Russia (Zhu, Verhoeven, et al., 2021). Although these two subspecies may meet at many non-breeding sites, including on the Central Asian Flyway (Das et al., 2025), *bohaii* generally winters in mainland southeast Asia, while *melanuroides* largely winters in Australia and Indonesia (Zhu et al., 2023).

**Figure 1.**
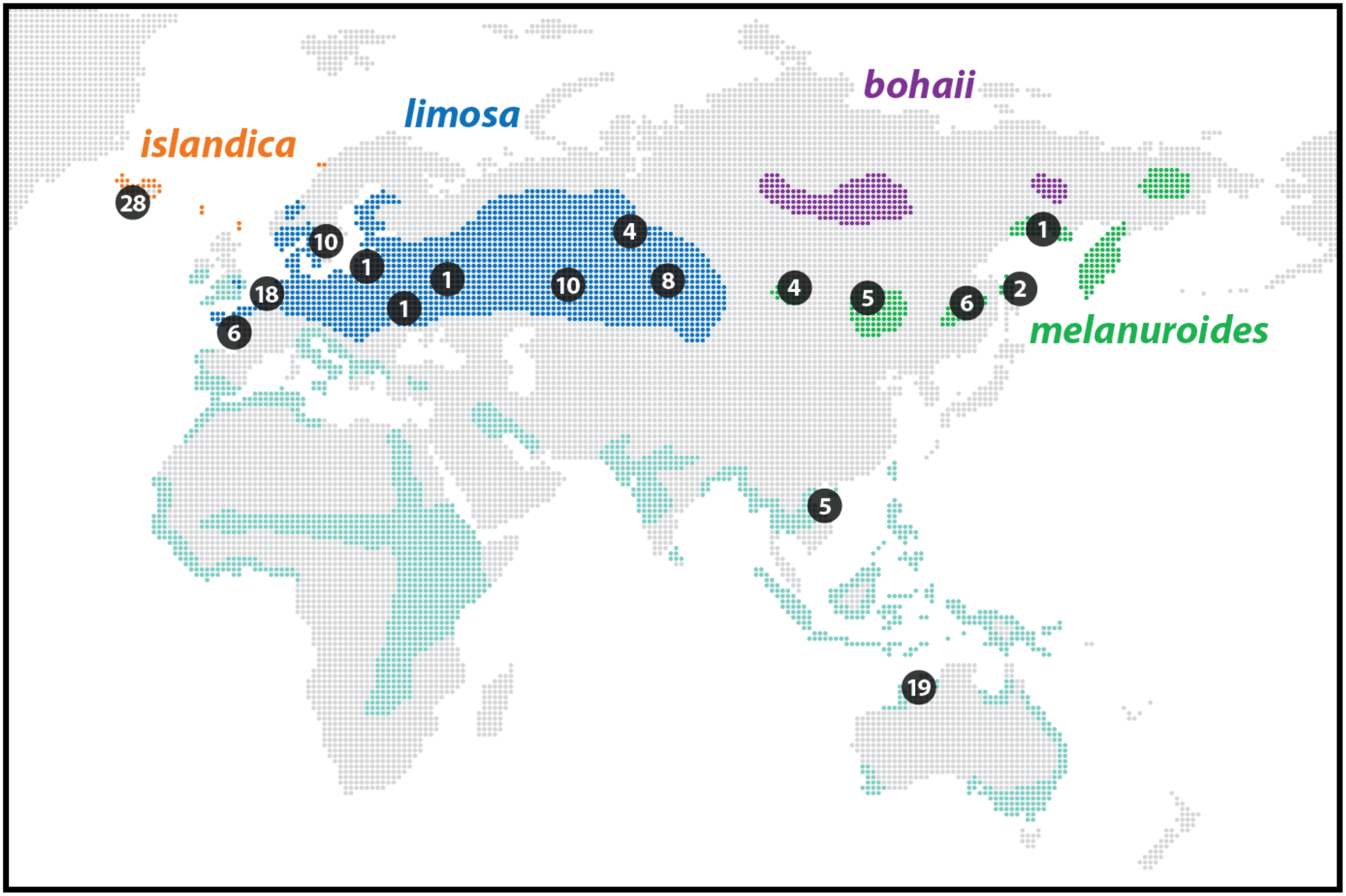
Global distribution and sampling of Black-tailed Godwits. Breeding ranges of four recognized subspecies are indicated by color; global non-breeding range is shown in light blue (ranges adapted from: BirdLife International, 2017; Zhu, Verhoeven, et al., 2021). Numbers indicate samples from each area included in final dataset (see Table S1 for details).

Previous investigations of global population genetic structure in Black-tailed Godwits using mitochondrial (mtDNA) and microsatellite markers broadly agreed on two main points: (1) little or no structure exists within the widely-distributed *limosa* subspecies, and (2) both *islandica* and *melanuroides* are strongly differentiated from *limosa* (Höglund et al., 2009; Trimbos et al., 2014; Zhu, Verkuil, et al., 2021). The apparent genetic isolation of *islandica* from other subspecies was so striking that researchers considered it a potential cryptic species, but ultimately confirmed its subspecies status (Elbourne, 2011; Gibson & Baker, 2012). Despite poor geographic sampling in east Asia, two studies noted that *melanuroides* appeared to be paraphyletic at the COI barcoding gene (Elbourne, 2011; Trimbos et al., 2014); with more complete genetic sampling and extensive ecological analysis, this was later understood to reflect a previously unrecognized subspecies on the East Asian-Australasian Flyway (*bohaii*; Zhu, Verkuil, et al., 2021).

The Palearctic range of Black-tailed Godwits includes large areas that were completely glaciated (western Europe) or predominantly ice-free (eastern Asia) at the LGM, implying a more recent history of colonization in the west. The simplest explanation for the current distribution of *islandica* would be a northward expansion to Iceland from breeding areas in western Europe as ice sheets retreated (<12,000 ybp). In this scenario, rapid genetic drift in a small, isolated founder population in Iceland would explain *islandica*’s surprisingly large differentiation in both mtDNA and microsatellites from *limosa* breeding in mainland western Europe (as proposed by Trimbos et al., 2014). However, Zhu *et al*. (2021) found that mtDNA haplotypes of *islandica* were more closely related to the newly described *bohaii* subspecies than they were to *limosa*. This suggests a potential alternative scenario for the origin of *islandica*: westward expansion from northern Asia, rather than northward from mainland Europe. In this scenario, perhaps Black-tailed Godwits existed during the LGM in a high-latitude form in unglaciated Beringia (i.e. the ancestor of *bohaii* and perhaps *melanuroides*) and a low-latitude form in southern Europe and Asia (i.e. *limosa*), which then came into secondary contact in western Europe after the post-LGM colonization of Iceland.

To explore the phylogeographic history of Black-tailed Godwits, and particularly the origin of the *islandica* subspecies, we use nextera-tagmented, reductively-amplified DNA (nextRAD) sequencing (Russello et al., 2015) to identify genome-wide single-nucleotide polymorphisms (SNPs) for population genetic analyses, and compare hypothesized evolutionary scenarios in an Approximate Bayesian Computation (ABC) framework (Collin et al., 2021). By reconstructing the evolutionary history of Black-tailed Godwits, we (1) elucidate the past and present relationships among extant populations, (2) reveal further unrecognized structure, and (3) generate a new hypothesis for the origin of the breeding population in Iceland.

## 2 MATERIALS AND METHODS

### 2.1 Sampling and DNA extraction

We assembled DNA samples representing all recognized breeding populations within the global range of Black-tailed Godwits (Figure 1, Table S1). Where possible, we used samples collected in known breeding areas. However, there were few samples available from breeding areas in eastern Asia; to increase coverage of genetic variation in that region, we included samples collected from non-breeding sites in Vietnam (these specific samples were shown to belong to the *bohaii* subspecies; Zhu et al., 2021) and Australia (presumed *melanuroides*). All tissue samples were acquired from museum collections or collected by the authors and colleagues in the field under all requisite permits appropriate to their respective countries and institutions.

We extracted genomic DNA from samples (blood or organ tissue samples preserved in 95% ethanol) using the DNeasy Blood and Tissue Kit (Qiagen) following the manufacturer’s instructions for tissue. Extract quality was first assessed on a 1.5% agarose gel to exclude extractions with insufficient yield or excessively degraded DNA. We then quantified DNA concentrations using a Qubit 3.0 fluorometer (Life Technologies), diluted extracts to achieve relatively even concentrations, and dried down samples in a SpeedVac concentrator (ThermoFisher Scientific). We delivered 57–168 ng of DNA of 149 individual godwits (Table S1) for SNP discovery and genotyping.

### 2.2 SNP genotyping using nextRAD sequencing

Genomic DNA was converted into nextRAD genomic fragment libraries (SNPsaurus, LLC, USA) following the method described by Russello et al. (2015). Genomic DNA was first fragmented with Nextera reagent (Illumina, Inc.), which also ligates short adapter sequences to the ends of the fragments. The Nextera reaction was scaled for fragmenting 10 ng of genomic DNA, although 20–30 ng of genomic DNA was used for input to compensate for degraded DNA in the samples and to increase fragment sizes. Fragmented DNA was then amplified, with one of the primers matching the adapter and extending 10 nucleotides into the genomic DNA with the selective sequence “GTGTAGAGCC”. Thus, only fragments starting with a sequence that can be hybridized by the selective sequence of the primer were efficiently amplified. PCR amplification was done at 74°C for 27 cycles. The nextRAD libraries were sequenced on an Illumina HiSeq-4000 at the Genomics Core Facility, University of Oregon, USA.

For SNP-calling, reads were first trimmed using custom scripts (SNPsaurus, LLC) in bbduk (BBMap tools; Bushnell, 2016). Next, a *de novo* reference was created from abundant reads (after removal of low-quality (phred-scale quality <20) and very high-abundance reads) and reads that aligned to these. All 137,337,664 reads were mapped to the reference with an alignment identity threshold of 95% using bbmap (BBMap tools). Genotype calling was performed using SAMtools and BCFtools (Danecek et al., 2021; samtools mpileup -gu -Q 10 -t DP, DPR -f ref.fasta -b samples.txt | bcftools call -cv - > genotypes.vcf), applying a minimum read depth filter of 7x. The genotype table was then filtered using VCFtools v.01.14 (Danecek et al., 2011) to remove SNPs called in <80% of samples and putative alleles with a population frequency <3%, to exclude artefactual variants. The resulting VCF file included 5,184 unique loci (150-bp sequences) containing 19,755 SNPs.

Additional cleaning was performed using VCFtools to remove indels (*n* = 463 SNPs), low-quality SNPs (phred-scale quality [QUAL] <999; *n* = 19 SNPs), and 4 samples that failed to sequence (2 from Australia, 1 from the Netherlands, and 1 from Sakhalin Island, Russia). Next, SNPs deviating from Hardy-Weinberg (HW) proportions in all four subspecies were identified and removed using VCFtools (*p* < 0.05; *n* = 89 SNPs). To ensure independence of loci, we used PLINK v.1.9 (Chang et al., 2015) to identify and remove all SNPs in linkage disequilibrium (LD; *r*^2^ >0.20; *n* = 10,805 SNPs). The LD-pruned data set included 145 individuals and 8,406 unlinked SNPs on 4,184 loci.

We then used VCFtools to calculate proportion of missing SNP calls per individual (range 1– 94%) and removed 9 individuals with >25% missing data. Because inclusion of related individuals can bias population genetic analyses (Anderson & Dunham, 2008; Rodríguez-Ramilo & Wang, 2012), we estimated individual pairwise relatedness in PLINK using the Identity-by-Descent estimator PI-HAT; excluding 7 individuals resolved all cases of relatedness involving half-siblings or closer (PI-HAT >0.20). The final data set included 129 individuals and 8,406 SNPs. We used VCFtools, PLINK, and PGDspider v.2.1.0.3 (Lischer & Excoffier, 2012) to convert data to different formats required for further analysis.

### 2.3 Inference of population structure and diversity

To assess major axes of genetic variation and structure, we performed a principal component analysis (PCA; Patterson et al. 2006) using the R (R Core Team, 2021) packages *gdsfmt* v.1.14.1 and *SNPRelate* v.1.12.2 (Zheng et al., 2012). We determined the number of ancestral populations or clusters (*K*) and ancestry proportions of these for each individual using ADMIXTURE v.1.3.0 (Alexander et al., 2009). We conducted 10 replicate runs (with random seeds) for each putative number of clusters (*K*) ranging from 1 to 8. We used cross-validation (CV) (Alexander & Lange, 2011) to assess how the CV error rate varied with increasing *K* values and which value provided the lowest CV error. Then, we used the CLUMPAK (Cluster Markov Packager Across K; Kopelman et al., 2015) web server (http://clumpak.tau.ac.il/) with default settings to summarize estimates of individual ancestry proportions to each cluster across replicate runs, inspect potential distinct solutions identified, and visualize the most likely ancestry proportions at each value of *K*.

Globally and for each putative population, we characterized genetic diversity by calculating nucleotide diversity (π), heterozygosity, and inbreeding coefficient (*F*_IS_) using VCFtools. We estimated the degree of genetic differentiation among populations by calculating pairwise *F*_ST_ (Weir & Cockerham, 1984) using the *diffCalc* function in the R package *diversity* v.1.9.90 (Keenan et al., 2013), with 95% confidence intervals derived from 500 bootstraps. We calculated *p*-values for *F*_ST_ estimates using the *pairwiseTest* function (1,000 permutations) in the R package *strataG* v.2.4.905 (Archer et al., 2017).

### 2.4 Population evolutionary relationships and demographic history

To visualize evolutionary relationships among populations, we first constructed an unrooted neighbor-joining tree based on Nei’s genetic distance (Nei, 1972) using the R packages *poppr* v.2.8.5 (Kamvar et al., 2014) and *ape* v.5.3 (Paradis & Schliep, 2019), with missing data replaced by mean allele counts, and node support calculated from 1,000 bootstraps.

We used TreeMix v.1.13 (Pickrell & Pritchard, 2012) to explore the most likely population topology while accounting for possible gene flow or admixture among branches. Using genome-wide allele frequency data, TreeMix estimates a maximum-likelihood tree of populations with the nodes and branch lengths representing the amount of genetic variance (or drift) shared among and within populations, respectively. Migration edges are added in a stepwise manner among populations, minimizing the genetic covariance unexplained by the tree. We performed 10 replicate TreeMix runs for each value of *m* (migration edges) from 1 to 5, and evaluated the change in log-likelihood as *m* was increased (Δ*m*) using the Evanno et al. (2005) method in the R package *OptM* v.0.1.3 (Fitak, 2019), to determine the optimal value of *m*. We then performed 1,000 bootstrap replicates in TreeMix using blocks of 250 SNPs to derive a consensus population tree topology with node supports using the R package *BITE* v.1.2.0008 (Milanesi et al., 2017). A final run was conducted using the consensus tree and the optimized number of migration edges using the full data set and the options ‘-tf consensus.tree -se’, to generate the final population graph with bootstrapped node supports.

Finally, we evaluated the support for 19 different possible scenarios of population divergence and admixture (Figure S3) using the ABC-RF statistical framework (Pudlo et al., 2016; Raynal et al., 2019) in the R package DIYABC-RF v.1.2.1 (Collin et al., 2021), relying on diyabc-RF-linux-v1.1.54 and abcranger-linux-v1.16.69 binaries. ABC-RF estimates posterior probabilities of historical scenarios, based on massive coalescent simulations of genetic data.

Simulations are compared to observed SNP data using summary statistics to identify the best-fitting model by calculating the number of RF classification votes and to approximate the posterior probability for the best model (Pudlo et al., 2016). The best-fitting posterior parameter distribution values for the best model can be estimated using a RF procedure applied in a regression setting (Raynal et al., 2019). Estimated parameters include the effective size (*N_e_*) for each population, admixture events and their rates (*r*), and split and admixture times (*t*).

To limit the number and complexity of potential scenarios, we limited extant populations to the four recognized subspecies, while reducing *limosa* and *melanuroides* to the largest and most homogenous samples within each. We then reduced the dataset to 7,658 SNPs (with a MAF ≥ 0.03) that were polymorphic across these individuals. Thus, our scenarios include four extant populations: *islandica* (*n* = 28), *limosa* West (*n* = 24), *bohaii* (*n* = 9), and *melanuroides* Central (*n* = 20).

The 19 evolutionary scenarios tested included different population topologies with or without historical admixture events (Figure S3). The scenario parameters were considered as random variables drawn from prior distributions (Table S2). We used DIYABC-RF to simulate 20,000 genetic data sets per scenario, with the same properties as the observed data set (number of loci and proportion of missing data). Simulated and observed data sets were summarized using the whole set of summary statistics proposed by DIYABC-RF for SNP markers (Table S3), describing population genetic variation (e.g. heterozygosity, proportion of monomorphic loci), differentiation (e.g. *F*_ST_ and Nei’s genetic distances), or admixture (e.g. admixture coefficient, *f_3_* and *f_4_* statistics; Patterson et al., 2012); see the full list and details in Table S3. Linear discriminant analysis (LDA) components were also used as additional summary statistics (Estoup et al., 2012).

We used the random forest (RF) classification procedure (Pudlo et al., 2016) to compare the likelihood of the competing scenarios with DIYABC-RF. RF is a machine-learning algorithm that uses hundreds of bootstrapped decision trees to perform classification, using the summary statistics as a set of predictor variables. Some simulations are not used in decision tree building at each bootstrap (i.e., the out-of-bag simulations), and are used to compute the “*misclassification error rate*”, also known as the “*prior error rate*”; this metric provides a direct method for estimating the cross-validation error rate (Pudlo et al., 2016). The classification performance, and thus the discrimination power among the tested scenarios under the present simulation procedure, can be directly visualized using the confusion matrix that is produced at this step. The confusion matrix provides a global account of how well simulated data sets generated under each scenario are properly classified (or not) by the RF procedure to the scenario from which they were generated (Schrider & Kern, 2018). The confusion matrix can thus be used to approximate Type-I and Type-II error rates associated with the selected scenario.

We built a training set of 20,000 simulated data sets per scenario, with the same number of loci and individuals as the observed data set, and then grew classification forests of 1,000 decision trees. The RF computation provides a classification vote for each scenario (i.e., the number of times a model is selected from the decision trees). We selected the scenario with the highest classification vote as the most likely scenario, and we estimated its posterior probability following the recommendation of Pudlo et al. (2016). We assessed the global performance of the classification procedure and the confidence in the ABC-RF scenario choice procedure by calculating the prior error rate based on the available out-of-bag simulations, together with the confusion matrix and the associated Type-I and Type-II error rates. We repeated the RF analysis 10 times to ensure that the results converged. As two scenarios (18 and 19; Figure S3) stood out with nearly equally good support, we replicated this ABC-RF analysis considering only these two and increasing the number of simulations to 100,000, in order to assess the one best fitted to the data.

For the best-supported model, we estimated posterior distribution values of all parameters using a regression by RF methodology (Raynal et al., 2019) in DIYABC-RF. We used a classification forest of 1,000 decision trees, based on a training set of 100,000 simulations, to conduct the parameter estimations. We converted divergence time estimates to years assuming a generation time of 8 years (delayed maturity with adult annual survival ca. 0.86; Méndez et al., 2018). All of the steps involved in the ABC-RF analysis (simulations, computation of summary statistics, model checking, scenario comparisons, and estimations of parameter posterior distributions) were performed with the DIYABC-RF package in R.

To infer recent changes in effective population size (within the past ∼500 generations) using linkage disequilibrium (LD), we used the program *GONE* (Santiago et al., 2020). Since *GONE* requires genomic position of the SNP along a reference genome to compute LD patterns, we used bwa-mem 0.7.19 to map the original nextRAD loci (150bp) onto a newly generated chromosome assembled reference genome of the closely-related Hudsonian Godwit (*Limosa haemastica*, hereafter HUGO; NCBI accession # JCFYJJ000000000). The genomic coordinates of the raw SNP VCF file (including 19,755 SNPs) were converted into the new HUGO reference coordinate system. We only kept loci that mapped uniquely to autosomal chromosomes and scaffolds larger than 1Mb in the HUGO reference (with a mapping quality ≥ 60), thus also excluding the Z/W sex chromosomes. For each population, genotype data were converted to PLINK format ped/map files (PLINK v.1.9) and analyzed using *GONE* with default parameters except for the following: unphased diploid genotypes and constant recombination rate of 1.98 cM/Mb (as per Kawakami et al., 2014; McAuley et al., 2024; Pigozzi, 2016). Each population-specific analysis used a mean (median) [min–max] number of SNPs of 12,439 (12,476) [9,156–14,784]. To obtain robust statistical estimates and confidence intervals, we ran 30 independent runs of *GONE* with distinct random seeds for each population. Statistical post-processing of the independent runs for each population was performed using custom Python scripts (Python v.3.13.3). For each generation and population, the mean effective population size and 95% confidence intervals were calculated assuming a Student’s *t*-distribution with appropriate degrees of freedom (n - 1, where n = 30 runs). The 95% confidence intervals were computed using the standard error of the mean and the *t.interval()* function from the Python *scipy.stats* module.

## 3 RESULTS

### 3.1 Summary of nextRAD SNP data set

The final data set comprised 129 unrelated Black-tailed Godwits (Table S1) genotyped at 8,406 unlinked high-quality SNPs. On average, individuals were genotyped at 94.17% (range: 76–99%) of SNPs and with a mean read depth of 50.2 (range: 15–135). Each SNP was genotyped in an average of 121.4 (range: 108–129, or 84–100%) individuals. Globally, nucleotide diversity (π) was 0.255, and heterozygosity was 20.6% (Table 1).

**Table 1.**
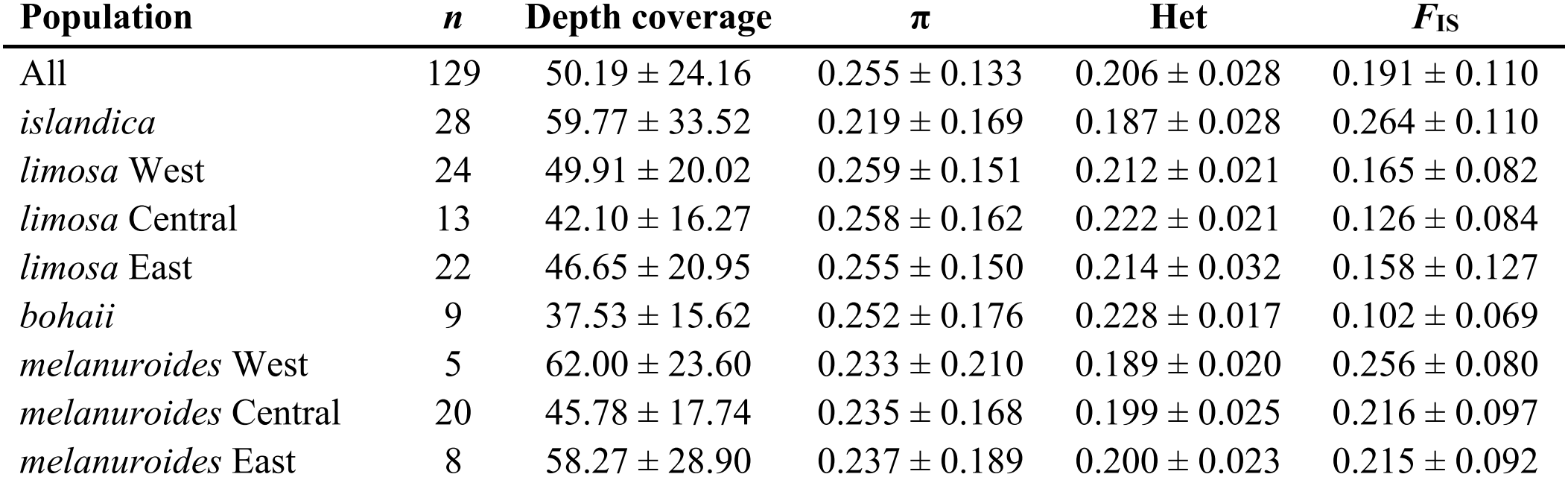
Descriptive statistics per population (mean ± SD) for final data set. π = nucleotide diversity; Het = heterozygosity, *F*_IS_ = inbreeding coefficient.

| **Population** | ***n*** | **Depth coverage** | **π** | **Het** | ***F*<sub>IS</sub>** |
|---|---|---|---|---|---|
| All | 129 | 50.19 ± 24.16 | 0.255 ± 0.133 | 0.206 ± 0.028 | 0.191 ± 0.110 |
| *islandica* | 28 | 59.77 ± 33.52 | 0.219 ± 0.169 | 0.187 ± 0.028 | 0.264 ± 0.110 |
| *limosa* West | 24 | 49.91 ± 20.02 | 0.259 ± 0.151 | 0.212 ± 0.021 | 0.165 ± 0.082 |
| *limosa* Central | 13 | 42.10 ± 16.27 | 0.258 ± 0.162 | 0.222 ± 0.021 | 0.126 ± 0.084 |
| *limosa* East | 22 | 46.65 ± 20.95 | 0.255 ± 0.150 | 0.214 ± 0.032 | 0.158 ± 0.127 |
| *bohaii* | 9 | 37.53 ± 15.62 | 0.252 ± 0.176 | 0.228 ± 0.017 | 0.102 ± 0.069 |
| *melanuroides* West | 5 | 62.00 ± 23.60 | 0.233 ± 0.210 | 0.189 ± 0.020 | 0.256 ± 0.080 |
| *melanuroides* Central | 20 | 45.78 ± 17.74 | 0.235 ± 0.168 | 0.199 ± 0.025 | 0.216 ± 0.097 |
| *melanuroides* East | 8 | 58.27 ± 28.90 | 0.237 ± 0.189 | 0.200 ± 0.023 | 0.215 ± 0.092 |

### 3.2 Population structure and diversity

The first two axes (PC1–2) of the principal component analysis clustered individuals in three major groups corresponding to the subspecies *islandica*, *limosa*, and *melanuroides*, with *bohaii* forming a fourth cluster intermediate between *limosa* and *melanuroides* (Figure 2a).

**Figure 2.**
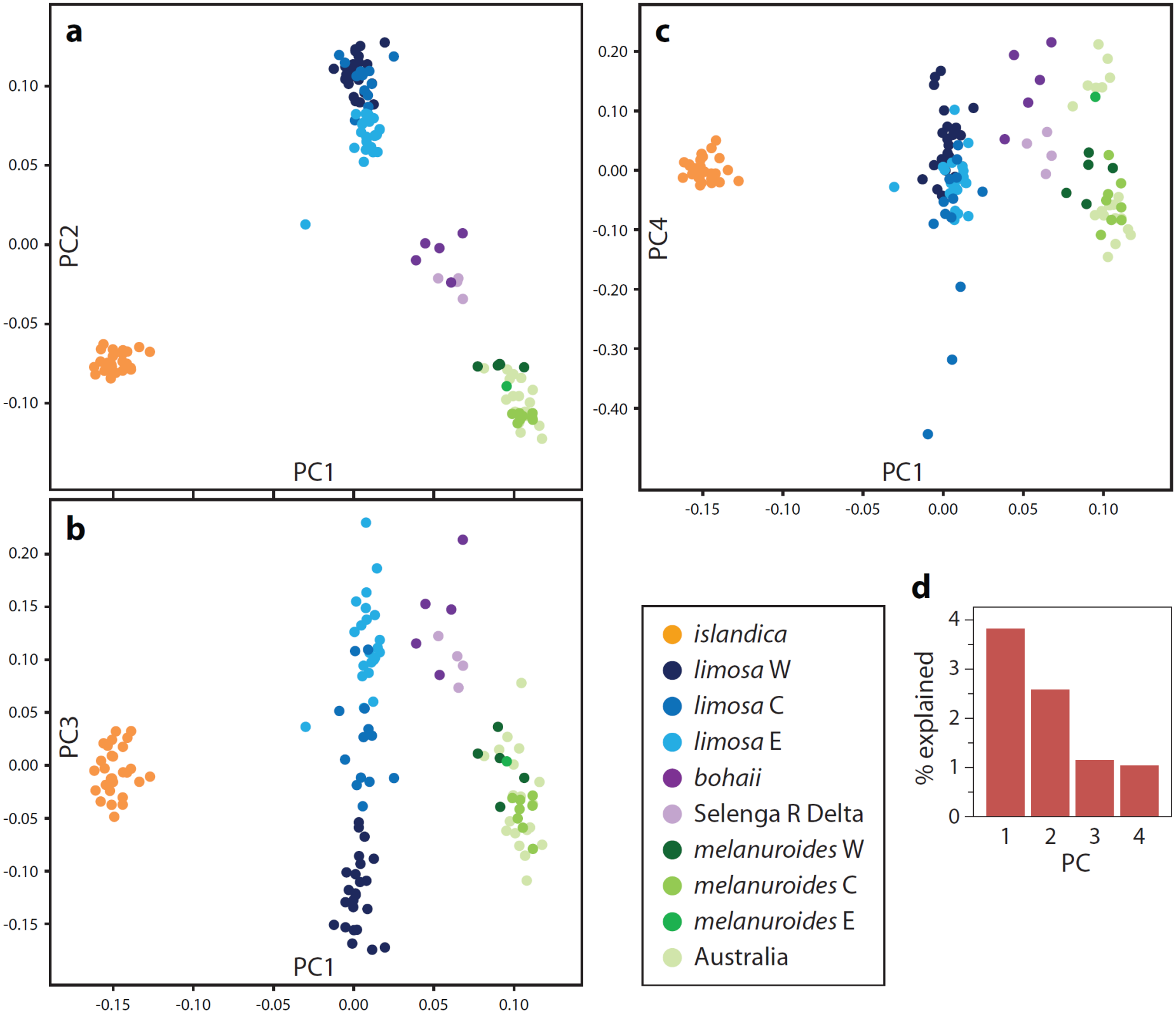
Population structure estimated by principal component analysis. The individual scores (*n* = 129 individuals) for the first four principal components (PC1–4) are shown. Scree plot (lower right) indicates the proportion of genetic variance explained by each PC (8.54% of total variation explained).

Clustering on PC1–2 also demonstrated that breeding samples from the Selenga River Delta formed a group with non-breeding *bohaii* individuals sampled in Vietnam, and confirmed that all non-breeding samples from NW Australia belonged to *melanuroides*. PC3 primarily described clinal variation along a longitudinal axis within *limosa*, in which individuals from western Europe (*limosa* West) were distinguished from both eastern Europe (*limosa* Central) and central Asia (*limosa* East), which showed more overlap (Figure 2b). PC4 described further variation within *melanuroides*, in which the most northeastern breeding individual (*melanuroides* East) was distinguished from the two other breeding areas (*melanuroides* West and Central) in eastern Asia (Figure 2c). PC4 also showed that non-breeding individuals from Australia formed two distinct clusters, one (*n* = 7) grouping with *melanuroides* East and the other (*n* = 12) with *melanuroides* Central (Figure 2c). PC1–4 explained 8.54% of total variation (Figure 2d), and additional PCs (5–6) revealed no important geographical structure (not shown). Hereafter, we will refer to eight putative populations, with membership as indicated in the PCA analysis.

Genetic ancestry analyses with ADMIXTURE for *K* = 3 ancestral populations provided the lowest CV error criterion (Figure S1) and 100% support for the major clusters across 10 replicate runs. At *K* = 3, inferred lineages strongly corresponded with the *islandica*, *limosa*, and *melanuroides* subspecies, respectively, with *bohaii* appearing as an admixed group between the *limosa* and *melanuroides* lineages (Figure 3). Additional structure identified in the PCA was apparent at *K* = 4 and 5; that is, the strong longitudinal cline within *limosa*, and the clear sub-structuring among three *melanuroides* breeding regions, two of which (*melanuroides* Central and East) are clearly represented in the non-breeding Australian samples. Inferring additional lineages (*K* = 6–8) revealed no further important geographic structure (Figure S1).

**Figure 3.**
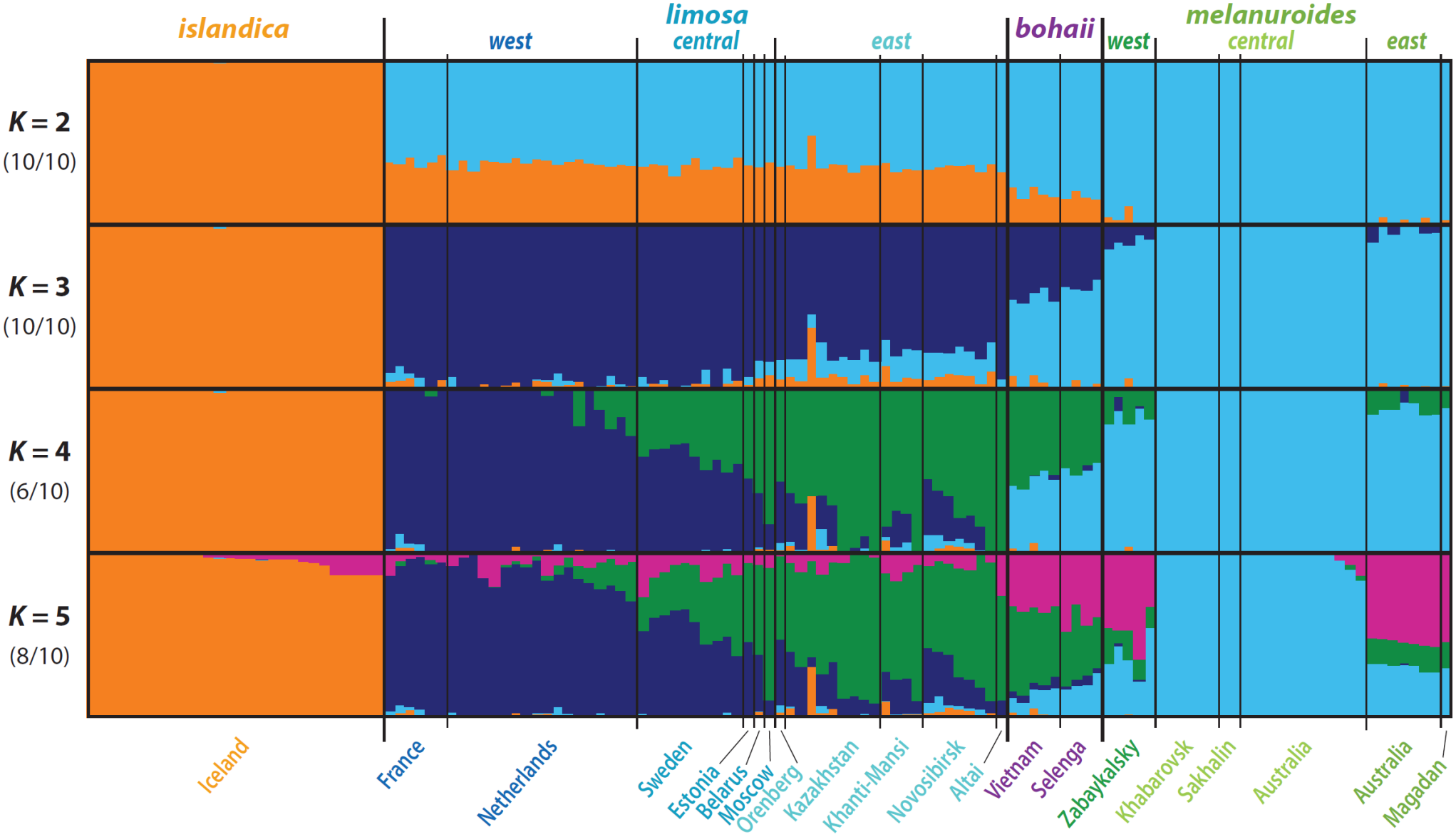
Individual genetic ancestries assigned to major clusters for *K* = 2–5 estimated using ADMIXTURE. At each value of *K*, the ancestry proportions for the 129 individuals for the dominant solution were determined by CLUMPAK summary of 10 replicate runs. Numbers in parenthesis indicate proportion of replicate runs contributing to the dominant solution (see Figure S2 for *K* = 6–8). Names below plot indicate sampling locations (see Figure 1 and Table S1); colors indicate eight inferred breeding populations. Breeding sample locations (at bottom) are ordered west to east, and non-breeding sample locations (Vietnam and Australia) are placed next to breeding samples they clustered with in PCA analysis (Figure 2).

Globally, nucleotide diversity (π) was 0.255, and was lowest in *islandica* (π = 0.219; Table 1). In both *islandica* and *melanuroides* West, heterozygosity was relatively low (respectively, 0.187 and 0.189 vs. 0.206 globally) and the inbreeding coefficient *F*_IS_ was relatively high (0.264 and 0.256 vs. 0.191 globally; Table 1).

Pairwise *F*_ST_ values among the eight populations ranged from 0.006 to 0.104 and were all significantly different from zero (Table 2). The greatest values in all comparisons were observed with *islandica* (*F*_ST_ = 0.059–0.104). Differentiation was lowest among the three *limosa* groups (*F*_ST_ = 0.006–0.010) and slightly higher among *melanuroides* groups (*F*_ST_ = 0.017–0.022). Comparisons with *bohaii* indicated similar differentiation from *limosa* (*F*_ST_ = 0.016–0.026) and *melanuroides* (*F*_ST_ = 0.017–0.027).

**Table 2.**
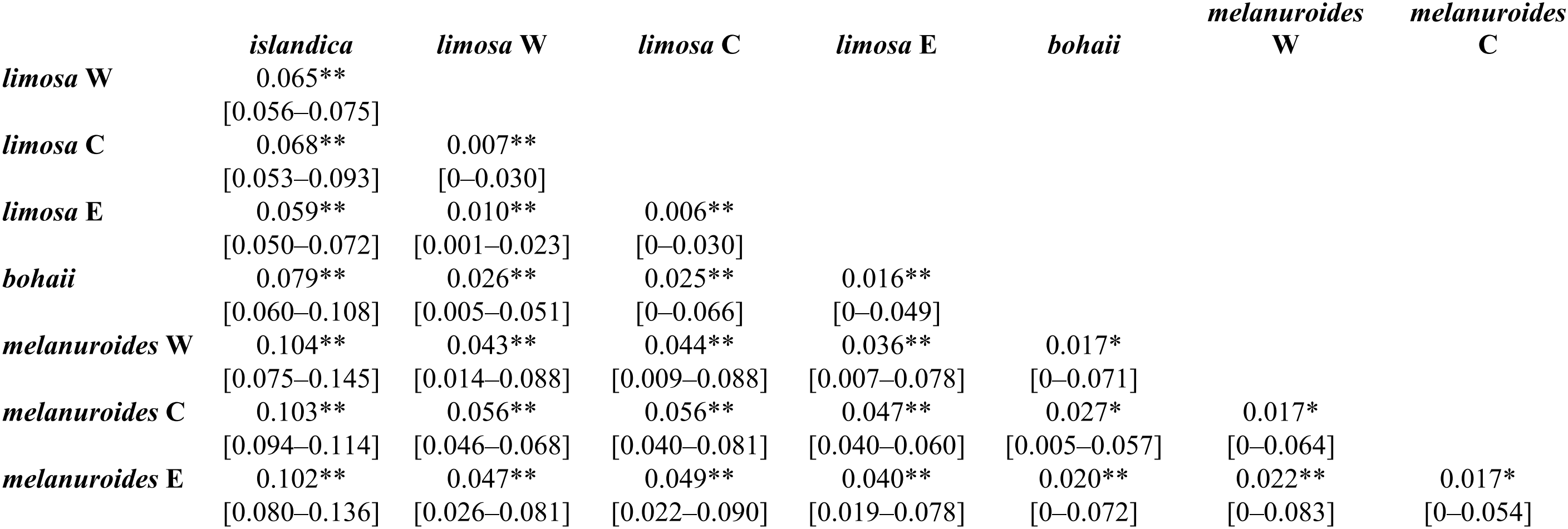
Mean population pairwise *F*_ST_ and 95% confidence intervals (in brackets) of estimates. All estimates are significantly different from zero (1,000 permutations; *\*p* < 0.01, *\*\*p* < 0.001).

|  | ***islandica*** | ***limosa* W** | ***limosa* C** | ***limosa* E** | ***bohaii*** | ***melanuroides* W** | ***melanuroides* C** |
|---|---|---|---|---|---|---|---|
| ***limosa* W** | 0.065** |  |  |  |  |  |  |
|  | [0.056–0.075] |  |  |  |  |  |  |
| ***limosa* C** | 0.068** | 0.007** |  |  |  |  |  |
|  | [0.053–0.093] | [0–0.030] |  |  |  |  |  |
| ***limosa* E** | 0.059** | 0.010** | 0.006** |  |  |  |  |
|  | [0.050–0.072] | [0.001–0.023] | [0–0.030] |  |  |  |  |
| ***bohaii*** | 0.079** | 0.026** | 0.025** | 0.016** |  |  |  |
|  | [0.060–0.108] | [0.005–0.051] | [0–0.066] | [0–0.049] |  |  |  |
| ***melanuroides* W** | 0.104** | 0.043** | 0.044** | 0.036** | 0.017* |  |  |
|  | [0.075–0.145] | [0.014–0.088] | [0.009–0.088] | [0.007–0.078] | [0–0.071] |  |  |
| ***melanuroides* C** | 0.103** | 0.056** | 0.056** | 0.047** | 0.027* | 0.017* |  |
|  | [0.094–0.114] | [0.046–0.068] | [0.040–0.081] | [0.040–0.060] | [0.005–0.057] | [0–0.064] |  |
| ***melanuroides* E** | 0.102** | 0.047** | 0.049** | 0.040** | 0.020** | 0.022** | 0.017* |
|  | [0.080–0.136] | [0.026–0.081] | [0.022–0.090] | [0.019–0.078] | [0–0.072] | [0–0.083] | [0–0.054] |

### 3.3 Population evolutionary relationships and demographic history

The unrooted neighbor-joining (NJ) tree based on Nei’s distance supported internal monophyly of the *limosa* and *melanuroides* groups, with *bohaii* in an intermediate position between them (Figure 4a). The *islandica* population formed an independent branch from a central radiation, albeit with low node support.

**Figure 4.**
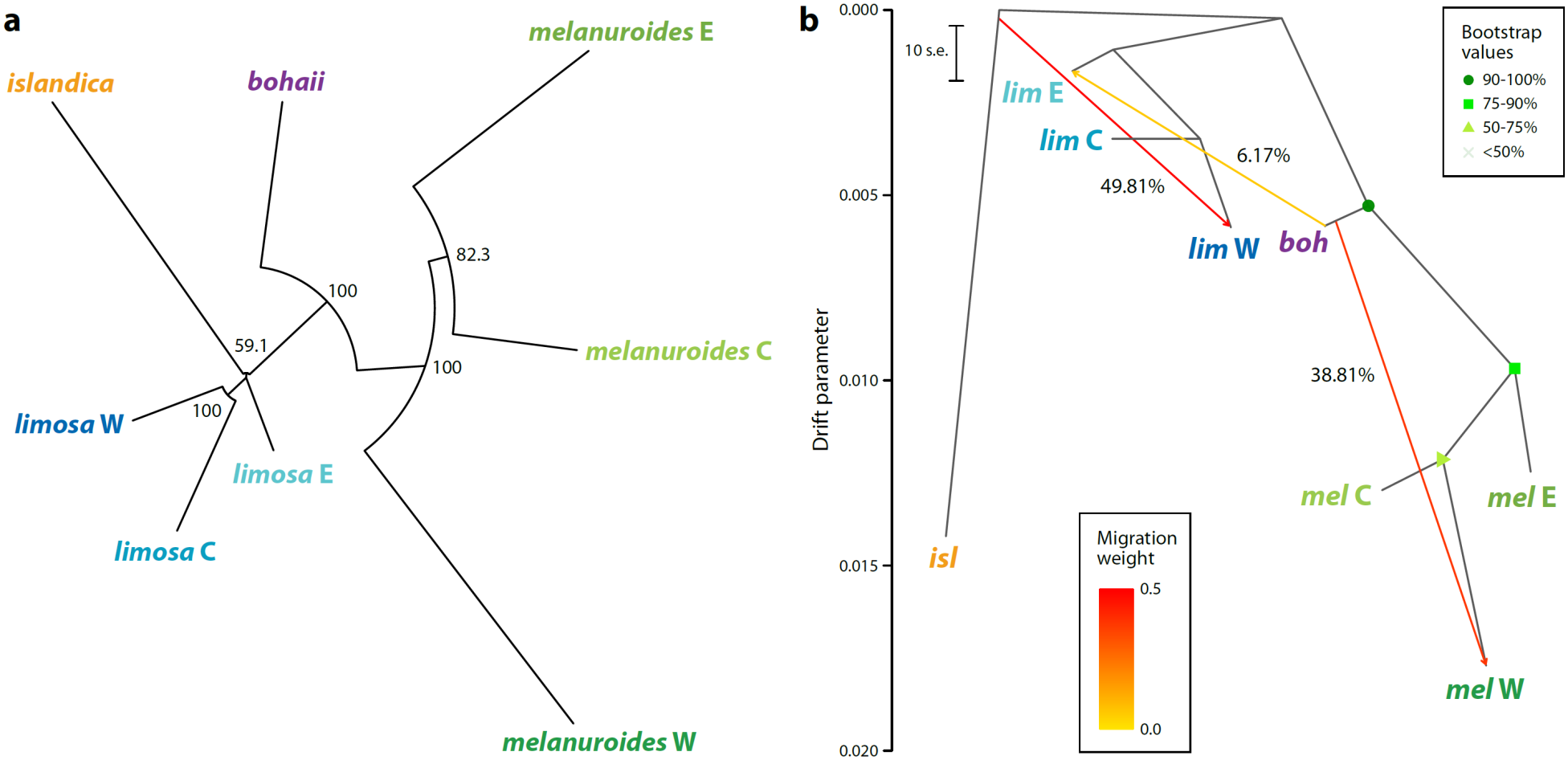
(a) Unrooted neighbor-joining tree of eight breeding populations of Black-tailed Godwits, based on Nei’s minimum distance. Numbers at nodes indicate bootstrapped node confidence (%). **(b)** Maximum-likelihood (ML) tree inferred by TreeMix with three migration edges (see Figure S2), including bootstrapped node confidence (upper right) and relative weight of admixture (lower left). Numbers on edges indicate proportion of recipient population ancestry resulting from admixture.

In TreeMix, change in likelihood and proportion of explained variance both supported a scenario with three migration edges (Figure S2). In this scenario (Figure 4b), the first migration edge indicated a strong contribution from the historical *islandica* lineage to *limosa* W. The long branch of *islandica* additionally represents a period of substantial drift since divergence and admixture. The second and third migration edges indicated admixture between *bohaii* and its neighboring populations, *melanuroides* West and *limosa* East, respectively.

We further investigated the population evolutionary history, branching order, admixture events, and times of these events in the DIYABC-RF analyses, using 7,658 SNPs that were polymorphic across all individuals in four populations (*islandica*, *limosa* West, *bohaii*, and *melanuroides* Central). Among 19 scenarios tested, the six most-supported scenarios (18, 19, 5, 16, 7, 17, respectively) had two things in common: (1) *bohaii* arising from an admixture of *limosa* and *melanuroides*, and (2) a relatively deep isolation of *islandica* from other subspecies (Figure 5 and Table S4). Among these scenarios, support was improved with the addition of an unsampled ‘ghost’ population, which diverged relatively early in the species’ history and then gave rise to *limosa* through admixture with *islandica* (scenarios 18 & 19; Figure 5 and Table S4). Some of these scenarios (e.g. 19, 17, 5) were difficult to discriminate from each other, since these are nested models generating elevated misclassification error rate (Table S5). Nevertheless, scenarios in which *islandica* was more closely related to *bohaii* or *melanuroides* than to *limosa* (scenarios 2, 3, 4, 8, 11, 13) received negligible support (Figure 5 and Table S4).

**Figure 5.**
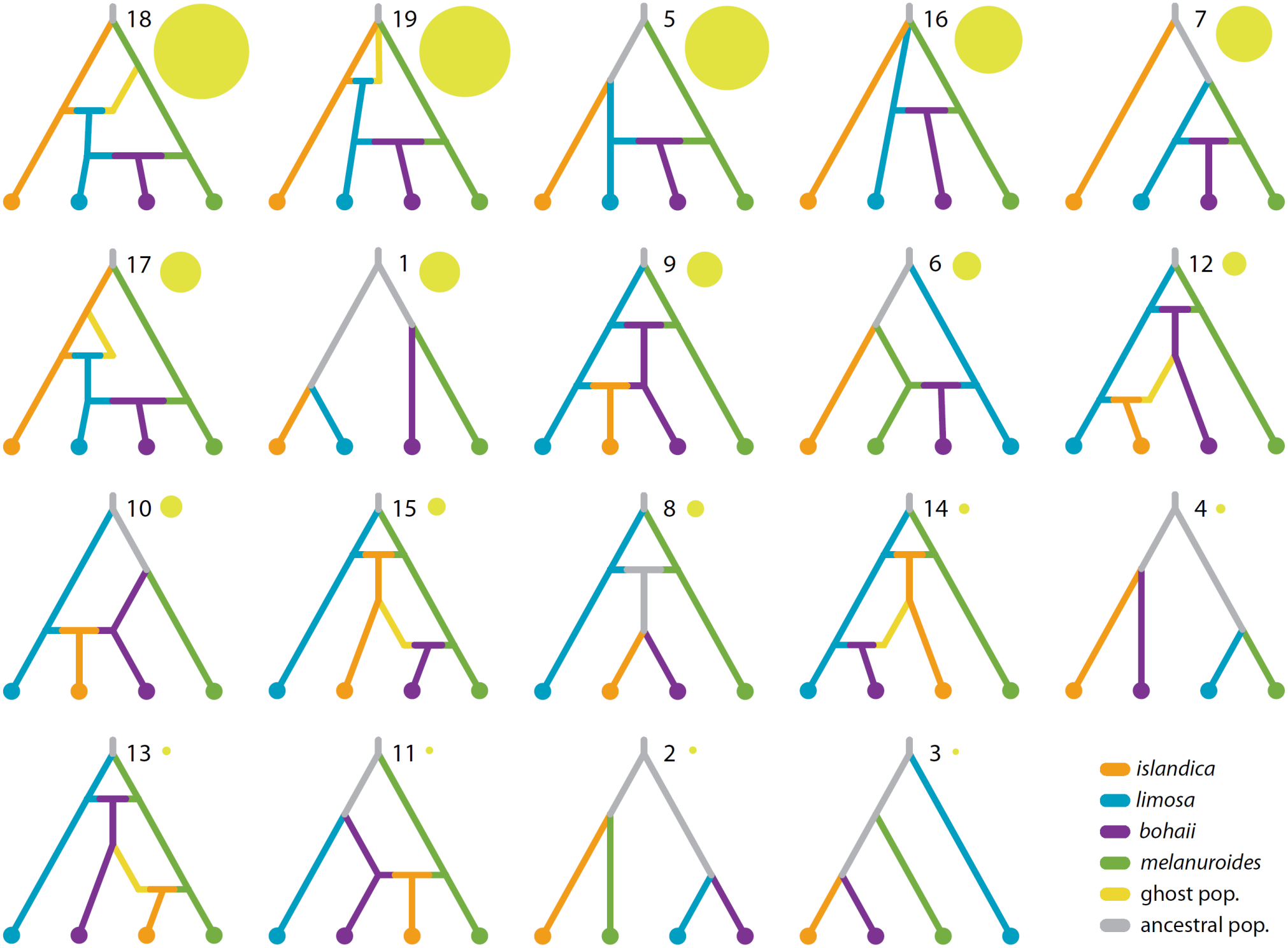
Nineteen scenarios for evolutionary relationships among four extant Black-tailed Godwit subspecies tested in DIYABC-RF analysis (numbers refer to scenario designations in Figure S3 and Table S4). From top left, scenarios are ordered by relative support inferred by proportion of Random Forest classification votes (Table S4); green circles indicate relative number of votes.

The two most-supported scenarios (18 & 19) were the most conceptually similar (Figure 5), received roughly equal support (Table S4), and were not entirely distinguishable by DIYABC-RF (Table S5). Therefore, to determine the final scenario, we excluded the other 17 scenarios and re-ran the DIYABC-RF model choice procedure with only these two and with more simulations (100k per scenario). Scenario 19 received more support in all 10 replicate runs, with a mean posterior probability of 54% and a prior misclassification error rate of 8.0% (Table S6).

For scenario 19, we estimated each of the 11 demographic parameters within the ABC-RF framework (Table S7). Timing parameter estimates support the existence of three main lineages approximately 50K ybp (5^th^–95^th^ quantiles: 13.1–93.1K) and up to the Last Glacial Maximum (Figure 6a). More recently, *limosa* arose from admixture between *islandica* and an unsampled ‘ghost’ population (15.6K ybp; 2.7–39.8K), followed closely by the admixed origin of *bohaii* (15.3K ybp; 2.1–31.9K); due to high estimate uncertainty, these two events were essentially indistinguishable in time, rather than clearly sequential.

**Figure 6.**
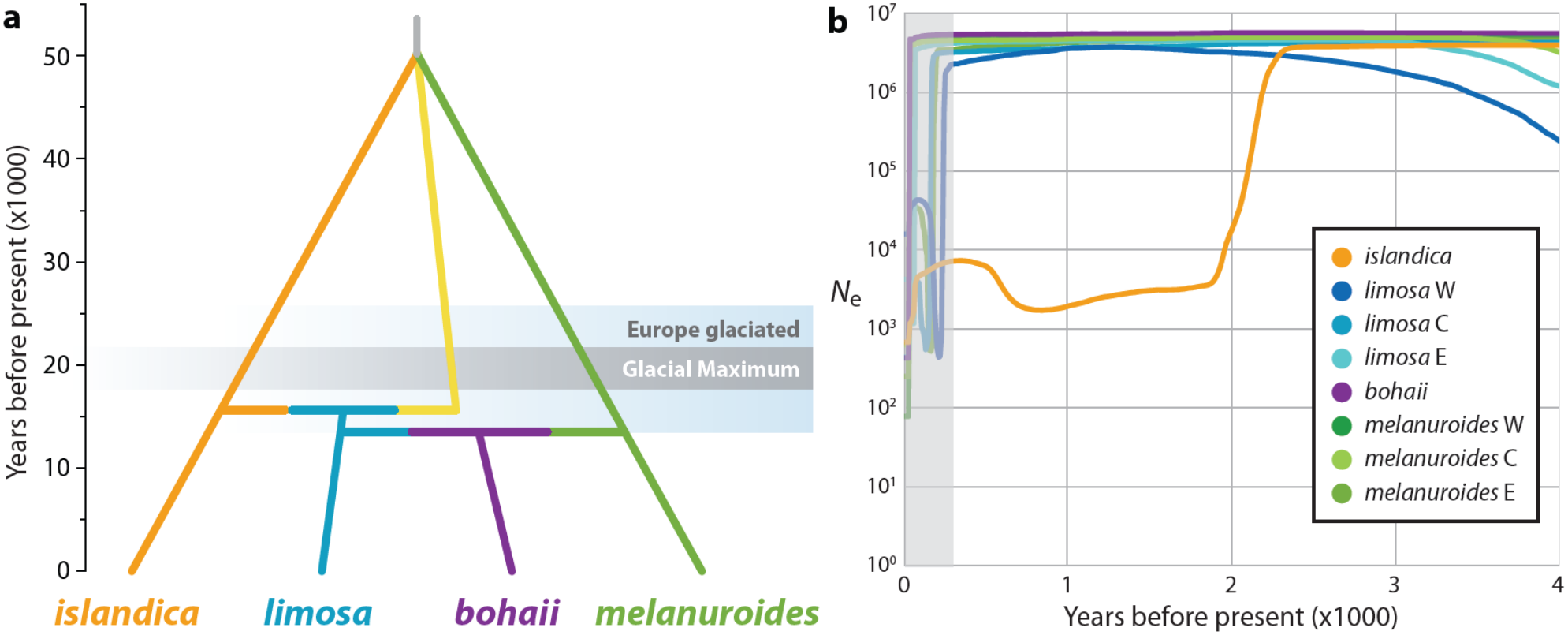
**(a)** Best-supported scenario for evolutionary relationships among four extant Black-tailed Godwit subspecies in DIYABC-RF analysis (scenario 19; see Figures 5 and S3 and Tables S2 and S6 for details), scaled to relative time-parameter estimates (converted to years assuming a generation time of 8 years). Yellow line indicates inferred ‘ghost’ population. For reference, approximate timing of Last Glacial Maximum and most recent glaciation of Europe are shown. **(b)** Effective population size (*N*_e_) through last 4,000 years for eight breeding populations of Black-tailed Godwits, as inferred by *GONE*. The very recent decline in *limosa*, *bohaii* and *melanuorides* over the last 300 years (∼40 generations; gray box) are considered unreliable because they may reflect recent change in population structure or admixture.

The evolutionary independence of *islandica* was further supported by the *GONE* analysis (Figures 6b and S4). Effective population sizes (*N*_e_) in the other seven populations were uniformly high and followed similar trajectories in recent millennia, reflecting their shared history and patterns of admixture. In contrast, *islandica* experienced a severe demographic bottleneck ca. 1,800–2,300 years ago, with evidence of partial recovery in the last 600 years.

## 4 DISCUSSION

Our revisitation of global population structure in Black-tailed Godwits generally supports the four currently recognized subspecies, although we identified some uncertainty in the precise geographical boundary between the breeding ranges of *L. l. bohaii* and *melanuroides*, and revealed some previously unrecognized structure within *melanuroides* that warrants further investigation. In general, our results support patterns previously shown in this and other migratory shorebird species, in which genetic structure is stronger in populations breeding at high latitudes and using coastal, intertidal non-breeding habitats (Conklin et al., 2022, 2024; Wenink et al., 1996), and weaker in those breeding at lower latitudes and using continuous, inland non-breeding habitats (Hung et al., 2013; Rönkä et al., 2012; Verkuil et al., 2012). Our test of evolutionary scenarios revealed how extant populations could be traced back to three major lineages that survived the Last Glacial Maximum, and generated a new hypothesis for how godwits established a breeding population in Iceland.

### The origin of the *islandica* subspecies

As Iceland was completely covered by ice sheets at the LGM, Black-tailed Godwits must have colonized the breeding area of *islandica* after glaciers retreated (<12,000 ybp). However, differences in sampling and contradictory results from different genetic markers in previous studies (Elbourne, 2011; Höglund et al., 2009; Trimbos et al., 2014; Zhu, Verkuil, et al., 2021) left it uncertain whether *islandica* was more closely related to *limosa* or *bohaii*, and therefore whether Iceland was colonized from a European or Asian lineage. Our results clearly show that *islandica* is most closely related to *limosa* (Figures 2–5, Table 2), but was isolated from other lineages for perhaps tens of thousands of years before the admixed origins of *limosa* and *bohaii* (Figure 6a). Thus, the unlikely scenario of colonization of Iceland from an Asian lineage can safely be ruled out.

However, our results also do not support the simplest scenario of a recent (post-glacial) colonization from western Europe by *limosa*, followed by rapid drift in a small founder population in Iceland, for which we would expect clearer indications in measures of heterozygosity and inbreeding (Table 1). As one of three main lineages that diverged well before the LGM (Figure 6a), the degree of genetic differentiation by *islandica* appears to have resulted largely from extended isolation, rather than rapid drift alone. This independent evolution could not have occurred primarily in Iceland, as it was glaciated for much of this period, and also largely occurred before *limosa* existed in its current form. We propose a new scenario for these two subspecies that is consistent with all of our results: (1) two lineages existed in ice-free refugia in southern Europe during the LGM; (2) the more westerly of these populations expanded northward to Iceland after the glaciers retreated; (3) subsequently, admixture of the two lineages occurred in mainland Europe, either through westward expansion by the easterly population or panmixia in increasingly connected habitats, giving rise to present-day *limosa*; (4) reproductive isolation in Iceland promoted additional differentiation from mainland Europe. Thus, the historical *islandica* lineage was essentially replaced in continental Europe through admixture at its geographical point of origin and currently only exists in Iceland. The severe demographic bottleneck we detected in *islandica* (Figure 6b) supports the population’s independent trajectory relative to the rest of the species, and could indicate the timing and impact of isolation from mainland godwits, or could reflect later disruptions specific to Iceland.

There is independent evidence to support the persistence of godwits in Europe during the LGM. Employing species distribution models, Arcones et al. (2021) used paleoclimatic maps and present-day climatic niches to predict the breeding range available at the LGM for many migratory shorebirds, including Black-tailed Godwits. They determined that likely godwit breeding habitat at the LGM was limited to a number of isolated refugia, mostly clustered in three temperate (ca. 35–45°N) areas: the western Mediterranean (present-day Spain, southern France, and Italy), the Black Sea region, and eastern China (Appendix S1 in Arcones et al., 2021). If our three inferred lineages (Figure 6a) were isolated in these regions at the LGM, one can imagine *islandica* and *limosa* arising from the two western refugia, and *melanuroides* expanding northward from eastern China. As pointed out by Arcones et al. (2021), there is also fossil evidence for the presence of Black-tailed Godwits in Europe during and prior to the LGM, including in the United Kingdom (ca. 10–130K ybp; Harrison, 1987), Poland (ca. 20–30K ybp; Tomek et al., 2011), Bulgaria (ca. 70–80K ybp; Boev, 2001), and Spain (ca. 850K ybp; Sánchez-Marco, 1999). Thus, godwits probably survived in mainland Europe through multiple Pleistocene glacial cycles.

At least nine other widespread Palearctic shorebird species have breeding populations in Iceland, which presumably must have colonized (or re-colonized) Iceland from mainland Europe after glaciers retreated northward. Genetic differentiation from the mainland Europe population by a recognized Icelandic subspecies has been demonstrated in Common Ringed Plover (*Charadrius hiaticula*; Thies et al., 2018), Eurasian Whimbrel (*Numenius phaeopus*; Tan et al., 2019), and Common Redshank (Ottvall et al., 2005; Tan et al., 2026), but has yet to be investigated in Common Snipe (*Gallinago gallinago*). In Purple Sandpiper (*Calidris maritima*), a purported Iceland subspecies was not supported genetically (Barisas et al., 2015). In four other species, Iceland and mainland Europe populations are considered the same subspecies: Eurasian Oystercatcher (*Haematopus ostralagus*), Dunlin (*Calidris alpina*), European Golden-plover (*Pluvialis apricaria*), and Red-necked Phalarope (*Phalaropus lobatus*). In a comparative framework, it would be interesting to investigate how species-specific rates of breeding and/or natal dispersal, and possibly varying levels of local adaptation to breeding habitats and phenologies, contribute to interspecific differences in the degree and timing of isolation of Iceland breeding populations.

### Current relationship of *islandica* and *limosa* subspecies

While our results support long-term independent evolution of *islandica* and *limosa*, it is surprising that we found no evidence of recent intermixing of these subspecies, given their substantial geographic overlap in the non-breeding season (Alves et al., 2010; Lopes et al., 2013), and clear evidence for clinal variation and gene flow in other parts of the species range. For comparison, equivalent analyses in two similar migratory shorebird species revealed apparent F1 hybrid individuals between subspecies with non-breeding overlap in western Europe: Bar-tailed Godwit subspecies *L. lapponica lapponica* and *taymyrensis* (Conklin et al., 2024) and Red Knot subspecies *Calidris canutus canutus* and *islandica* (Conklin et al., 2022). However, these species do not demonstrate the non-breeding ecological differences found among Black-tailed Godwit subspecies. Historically, *islandica* and *limosa* may have segregated into coastal and inland non-breeding sites, respectively (Alves et al., 2010), maintaining an ecological separation that could reinforce demographic isolation. Phenological differences in breeding areas also contribute to differences in migration timing that could discourage dispersal and thus interbreeding between these subspecies.

However, the subspecies may not remain demographically separated in the future, or even at present. Since the early 20^th^ century, the *islandica* population grew from ca. 2,000–3,000 individuals breeding exclusively in southwest Iceland to >50,000 individuals breeding across most lowland areas of the island (Gill et al., 2007; Gunnarsson et al., 2005). Along with this continuing population increase (Wetlands International, 2025), recent decades show an increasing spatial and ecological overlap of *islandica* and *limosa* at inland non-breeding sites (primarily rice fields) in Iberia (Lopes et al., 2013). As our samples were collected prior to 2016, and included *islandica* individuals from only southwest Iceland, we could have missed potential evidence of interbreeding if it were currently increasing, or restricted to the more recently colonized breeding areas of northern and eastern Iceland (Alves et al., 2019; Gunnarsson et al., 2005). To better describe the degree of demographic isolation and monitor changes in the future, we recommend more complete sampling, both geographically and temporally, in both subspecies, along with the greater resolution of whole genome sequencing. Such an approach would also better describe the demographic consequences of the dramatic recent population increase in *islandica*, which we were unable to detect in our analysis of historical *N*_e_ (Figure 6b).

Although Lopes et al. (2013), using a small, relatively conserved portion of the mtDNA Control Region (following Höglund et al., 2009), found that *islandica* and *limosa* individuals could be accurately assigned to subspecies by haplotype, two more recent studies using mtDNA each found a single individual with a *limosa* haplotype among godwits sampled in Iceland (Trimbos et al., 2014; Zhu, Verkuil, et al., 2021), suggesting some degree of population mixing. However, those two individuals clearly grouped with *islandica* when analyzed using microsatellites (Trimbos et al., 2014) or SNPs (this study), indicating that mtDNA haplotypes did not accurately represent genome-wide variation, and thus true subspecies membership. Such mitonuclear discordance is common and can arise from a number of processes (Toews & Brelsford, 2012); in this case, these could include incomplete lineage sorting, sex-biased historical gene flow, or complex episodes of contact unaccounted for by our relatively simple evolutionary scenarios. The effectiveness of diagnostic markers could be compromised in a current or future scenario of increased admixture between the subspecies.

### Geographic structure within *limosa*

Previous research described substantial variation in microsatellites and mtDNA, but no clear geographic structure, within the widespread *limosa* subspecies (Trimbos et al., 2014; Zhu, Verkuil, et al., 2021), suggesting panmixia across its large range. In contrast, we found a strong genetic cline within *limosa*, across more than 80 degrees of longitude from western France to central Russia (Figures 2 and 3). This could represent stable geographic variation, maintained through isolation-by-distance across the relatively continuous breeding range. An alternative and non-mutually exclusive explanation is that variation across the *limosa* range reflects a non-equilibrium state due to incomplete admixture between the two parent lineages that we inferred (Figure 6a). In that case, ongoing mixing within *limosa* could weaken the longitudinal cline and approach panmixia in the future.

Morphologically, *limosa* is the largest Black-tailed Godwit subspecies (Zhu, Verkuil, et al., 2021), but there is also longitudinal variation within this subspecies, with smaller individuals in western Europe than in eastern Europe and western Asia (Engelmoer & Roselaar, 1998). The largest and palest-plumaged individuals in the species are found in the southeastern part of the *limosa* range, in northern Kazakhstan and adjacent areas of south-central Russia (Smirnov et al., 2023), which led to the prior description of a separate subspecies *L. l. robustiformis* (Zarudny, 1918). Although not currently recognized, *robustiformis* might represent the evolutionary equivalent of subspecies associated with the central Asian steppe region in at least two ecologically similar shorebird species, Eurasian Curlew (*Numenius arquata suschkini*) and Eurasian Whimbrel (*N. phaeopus alboaxillaris*). The purported range of *robustiformis* largely overlaps with our sampling locations for *limosa* East (representing 18 of 22 samples; Figure 1). We found continuous clinal variation across *limosa* (Figures 2 and 3), and therefore no genetic support for considering *robustiformis* a distinct demographic unit. However, as we cannot definitively rule out the inclusion of migrants in our sampling of that geographical region, finer-scale sampling of known breeders may be required to evaluate the genetic distinctiveness of *robustiformis*.

Historically, European Black-tailed Godwits bred primarily on wet moorlands and peat bogs, but more recently found success in agricultural grasslands as this habitat began to dominate the landscape in the last 150 years (Beintema et al., 1995; Haverschmidt, 1963). Currently, most of the *limosa* subspecies breeds on managed pasturelands (Gill et al., 2007; Mischenko, 2020; Verhoeven et al., 2024), an adaptation that could have led to isolation of godwits breeding in these ‘new’ habitats. We found no genome-wide evidence of this within *limosa*, but our relatively low-coverage SNPs could easily miss signals of local adaptation or divergence restricted to specific genomic regions (Nosil et al., 2009). Conceivably, the particular distribution and proximity of anthropogenic breeding habitats across the *limosa* range prevented the formation of small-scale geographic structure that characterizes the rest of the species range. However, ongoing deterioration, fragmentation, and human abandonment of these productive agricultural habitats (Gill et al., 2007; Mischenko, 2020; Trimbos et al., 2011) could lead to increased sub-structuring within *limosa* in the future. A better understanding of the demographic consequences of adaptation to modified landscapes in Black-tailed Godwits could be achieved through whole genome analysis, with strategic sampling in space and time (Clark et al., 2023).

### Population structure in eastern Asia

The discovery and description of the *bohaii* subspecies (Zhu, Verkuil, et al., 2021) helped to explain seemingly anomalous results in previous genetic studies, which had assumed that all Black-tailed Godwits in eastern Asia were *melanuroides*. However, more recent findings, including our results, imply that population structure in the region remains incompletely understood.

First, results from varying genetic markers, partly using the same samples, disagree about the subspecies membership of godwits breeding in the Selenga River Delta in Russia. At the COI barcoding gene, two Selenga individuals grouped with *melanuroides* sampled in Australia, whereas a third individual grouped with samples from Vietnam (Elbourne, 2011; Trimbos et al., 2014), which were subsequently revealed to be *bohaii* (Zhu, Verkuil, et al., 2021). All three Selenga individuals sequenced at the mtDNA Control Region by Zhu et al. (2021) had haplotypes associated with *melanuroides*, not *bohaii*. However, the four Selenga samples in our study all grouped more closely with the Vietnam samples (*bohaii*) than with any breeding or non-breeding samples of *melanuroides* (Figures 2 & 3). Therefore, contrary to the conclusions of Zhu et al. (2021), it remains possible that the Selenga River Delta is solely a *bohaii* breeding area, or a zone of behavioral overlap and possible hybridization between the two subspecies.

Second, our understanding of the range boundaries among *limosa*, *bohaii*, and *melanuroides* was recently challenged by GPS-tracking of individuals from Bangladesh, where all three subspecies can be found in the non-breeding season (Das et al., 2025). Among 19 godwits tracked northward from Bangladesh, 16 migrated to breeding areas predicted by their mtDNA haplotypes; however, two individuals with *melanuroides* haplotypes migrated to the easternmost part of the expected *limosa* range, and one with a *limosa* haplotype migrated to the *bohaii* breeding range (Das et al., 2025). These unexpected results could reflect further mitonuclear discordance, our incomplete knowledge of a poorly studied region, recent behavioral changes in emerging social and environmental conditions, or a combination of factors.

Third, we found variation within *melanuroides* that suggests further unrecognized population structure on the East Asian-Australasian Flyway. Previous studies found relative homogeneity of COI and mtDNA haplotypes among breeding and non-breeding samples across the *melanuroides* range (Elbourne, 2011; Zhu, Verkuil, et al., 2021). By contrast, we found two clear groups among non-breeding individuals in northwest Australia, associated with breeding individuals from either Khabarovsk and Sakhalin Island, Russia (*melanuroides* Central) or the more northerly Magadan, Russia (*melanuroides* East). This suggests demographic isolation among the most easterly breeding areas, despite general mixing in the non-breeding season. There remain unsampled breeding populations in Kamchatka and Chukotka (Figure 1), which could represent even further population structure, or closely resemble our *melanuroides* East. Based on morphological variation, Zhu et al. (2023) predicted that *bohaii* and *melanuroides* might share many sites across the non-breeding range, although there is yet to be genetic or tracking evidence of *bohaii* in Australia. Understanding how these populations share the East Asian-Australasian Flyway, both geographically and ecologically, will require more comprehensive genetic, morphological, and tracking information, representing all breeding and non-breeding areas.

## DATA AVAILABILITY STATEMENT

Data relevant to all analyses (VCF and metadata) were deposited in DRYAD for review purposes. Demultiplexed nextRAD short-read data will be deposited in NCBI’s SRA archives upon acceptance of the manuscript.

## BENEFIT-SHARING STATEMENT

All genetic samples were collected with collaboration and/or consultation with local communities and under applicable permits, and all principal collaborators who provided samples are included as co-authors. The research addresses an international priority concern, which is the conservation of the study organism. Benefits from this research accrue from the sharing of our data and results with the scientific and stakeholder communities, both directly and on public databases as described above.

## ACKNOWLEDGEMENTS

We thank P. Palsbøll and R. Jansen for their help to develop the funding proposal, and to members of the Palsbøll and Fontaine laboratories at the University of Groningen and Montpellier for helpful discussions during project conception and analysis, respectively. We thank Marco van der Velde for laboratory assistance in Groningen, and E. Johnson and P. Etter (SNPsaurus) for sequencing, bioinformatics, and technical expertise. Analyses were performed on the Peregrine and Habrok high-performance computing clusters at the Centre for Information Technology of the University of Groningen and the Core Cluster of the Institut Français de Bioinformatique (IFB) (ANR-11-INBS-0013). For providing samples, we thank Ligue de protection des oiseaux Vendée, Moscow Lomonosov State University Zoological Museum, NIOZ Royal Netherlands Institute for Sea Research, Royal Ontario Museum, University of Aveiro, University of East Anglia, University of Groningen, University of Iceland, University of Washington Burke Museum, and Yale Peabody Museum. For godwit capture and field sampling, we thank numerous local volunteers around the globe. In Australia, we thank Broome Bird Observatory and the Australasian Wader Studies Group for logistical and field work support, and we acknowledge the Yawuru People via the offices of Nyamba Buru Yawuru Limited for permission to capture godwits on the shores of Roebuck Bay, traditional lands of the Yawuru people. The study was conducted under the state assignment of Lomonosov Moscow State University. Sampling was supported by BirdLife Netherlands, WWF-Netherlands (Australia), the Icelandic Research Fund (130412-051), and national funds through FCT – Fundação para a Ciência e a Tecnologia I.P., under the project CESAM-Centro de Estudos do Ambiente e do Mar, references UID/50017/2025 (doi.org/10.54499/UID/50017/2025) and LA/P/0094/2020 (doi.org/10.54499/LA/P/0094/2020). The core of this project was supported by a Dutch Research Council (NWO) grant to T.P. (ALW-Open Programme grant, “Ecological drivers of global flyway evolution” 824.01.001).

## AUTHOR CONTRIBUTIONS

J.R.C, Y.I.V, M.C.F and T.P conceived and designed the study. J.A.A, C.J.H, J.C.E.W.H., F.R. and P.S.T organized and performed field sampling and/or maintained individual resight-history databases. J.R.C and Y.I.V curated samples and conducted the labwork. J.R.C, M.J.M.L., L.T. and M.C.F analyzed and interpreted the data. J.R.C and M.C.F wrote the manuscript, with major contributions from Y.I.V. and T.P. All authors provided feedback and helped edit the manuscript.

## CONFLICT OF INTEREST

The authors declare no conflicts of interest.

## Notes

### Competing Interest Statement

The authors have declared no competing interest.

