## Supplementary file for "Revisiting the global phylogeography of Black-tailed Godwits *Limosa limosa*, with a new hypothesis for the origin of the *islandica* subspecies"

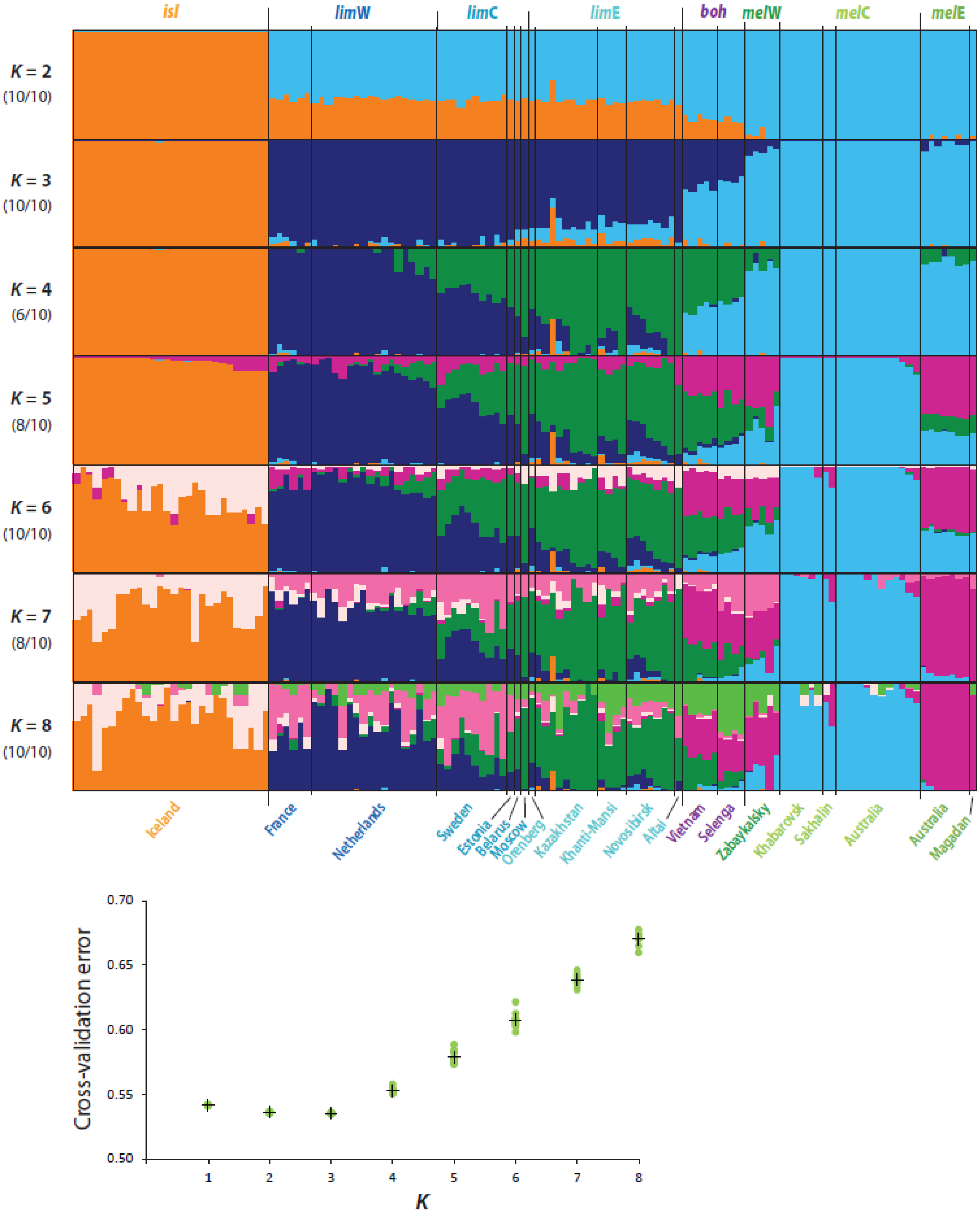

**Figure S1.** Individual genetic ancestries assigned to major clusters for $K = 2–8$ estimated using ADMIXTURE. At each value of $K$, the ancestry proportions for the 129 individuals were determined by CLUMPAK summary of 10 replicate runs. Numbers in parenthesis indicate proportion of replicate runs contributing to each solution. Below, mean (black cross) and range (green dots) of CV error values for 10 replicate runs of $K = 1–8$.

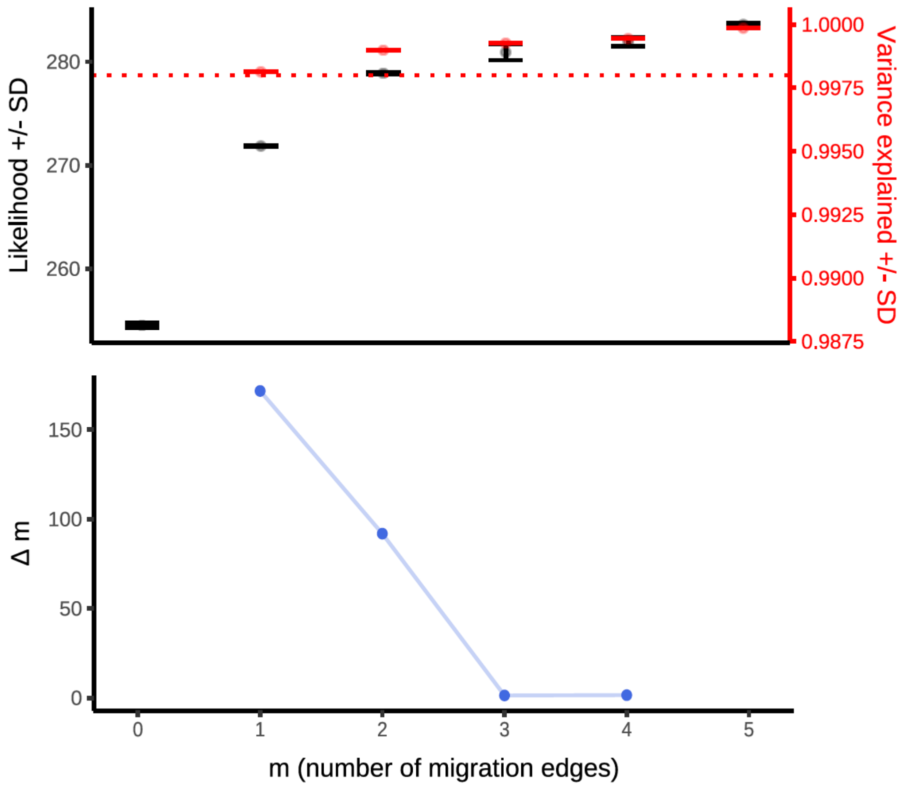

**Figure S2.** Best number of migration edges in TreeMix evaluated in *optM* (Evanno method; 10 replicate runs of 1–5 migration edges). Based on increases in proportion of variance explained (upper panel) and in log likelihood (lower panel), inclusion of three migration edges is best-supported.

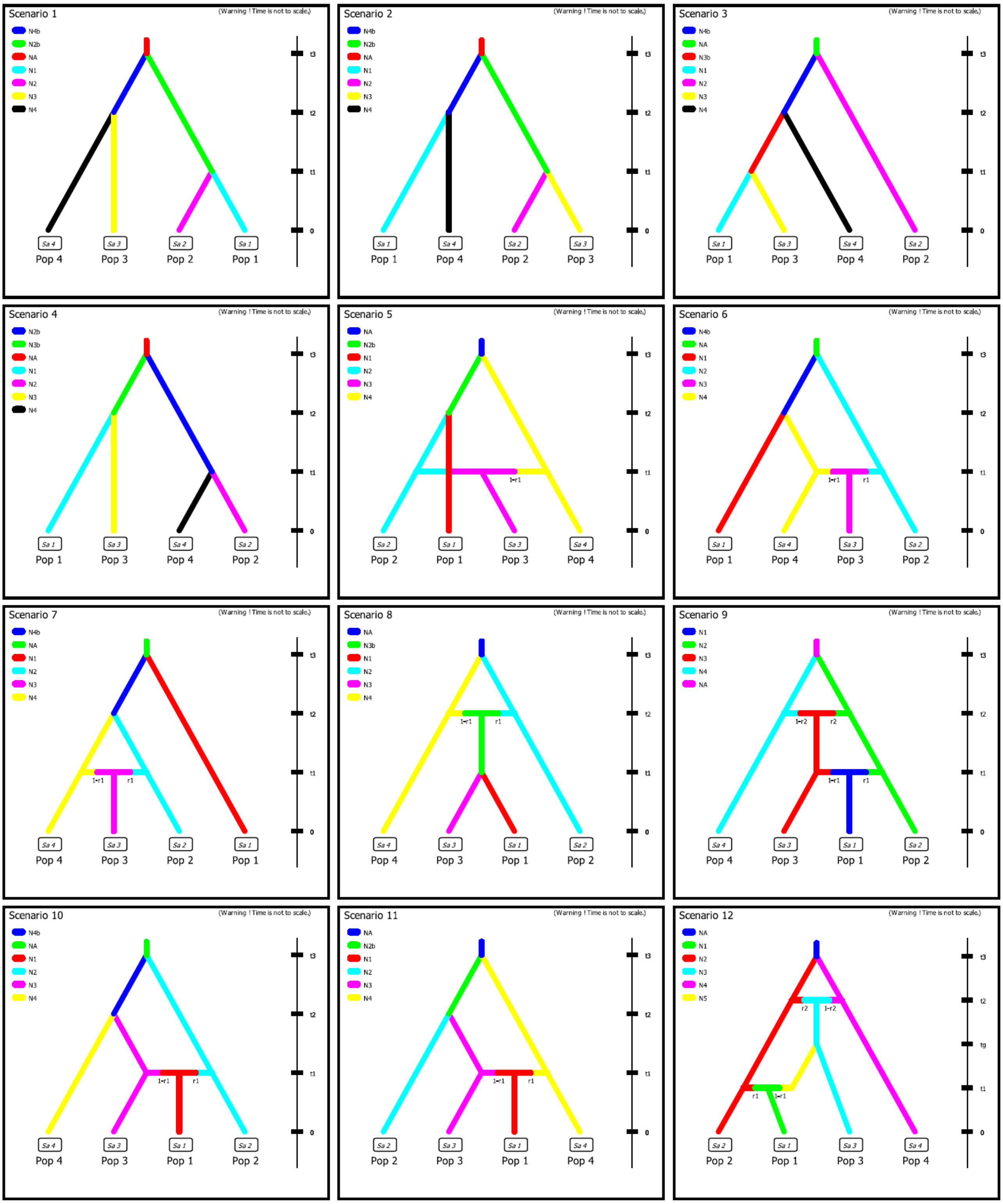

Scenario 1
(Warning ! Time is not to scale.)
N4b
N2b
NA
N1
N2
N3
N4
t3
t2
t1
0
Sa 4
Sa 3
Sa 2
Sa 1
Pop 4
Pop 3
Pop 2
Pop 1
Scenario 2
(Warning ! Time is not to scale.)
N4b
N2b
NA
N1
N2
N3
N4
t3
t2
t1
0
Sa 1
Sa 4
Sa 2
Sa 3
Pop 1
Pop 4
Pop 2
Pop 3
Scenario 3
(Warning ! Time is not to scale.)
N4b
NA
N3b
N1
N2
N3
N4
t3
t2
t1
0
Sa 1
Sa 3
Sa 4
Sa 2
Pop 1
Pop 3
Pop 4
Pop 2
Scenario 4
(Warning ! Time is not to scale.)
N2b
N3b
NA
N1
N2
N3
N4
t3
t2
t1
0
Sa 1
Sa 3
Sa 4
Sa 2
Pop 1
Pop 3
Pop 4
Pop 2
Scenario 5
(Warning ! Time is not to scale.)
NA
N2b
N1
N2
N3
N4
t3
t2
t1
0
1-r1
Sa 2
Sa 1
Sa 3
Sa 4
Pop 2
Pop 1
Pop 3
Pop 4
Scenario 6
(Warning ! Time is not to scale.)
N4b
NA
N1
N2
N3
N4
t3
t2
t1
0
1-r1
r1
Sa 1
Sa 4
Sa 3
Sa 2
Pop 1
Pop 4
Pop 3
Pop 2
Scenario 7
(Warning ! Time is not to scale.)
N4b
NA
N1
N2
N3
N4
t3
t2
t1
0
1-r1
r1
Sa 4
Sa 3
Sa 2
Sa 1
Pop 4
Pop 3
Pop 2
Pop 1
Scenario 8
(Warning ! Time is not to scale.)
NA
N3b
N1
N2
N3
N4
t3
t2
t1
0
1-r1
r1
Sa 4
Sa 3
Sa 1
Sa 2
Pop 4
Pop 3
Pop 1
Pop 2
Scenario 9
(Warning ! Time is not to scale.)
N1
N2
N3
N4
NA
t3
t2
t1
0
1-r2
r2
1-r1
r1
Sa 4
Sa 3
Sa 1
Sa 2
Pop 4
Pop 3
Pop 1
Pop 2
Scenario 10
(Warning ! Time is not to scale.)
N4b
NA
N1
N2
N3
N4
t3
t2
t1
0
1-r1
r1
Sa 4
Sa 3
Sa 1
Sa 2
Pop 4
Pop 3
Pop 1
Pop 2
Scenario 11
(Warning ! Time is not to scale.)
NA
N2b
N1
N2
N3
N4
t3
t2
t1
0
1-r1
r1
Sa 2
Sa 3
Sa 1
Sa 4
Pop 2
Pop 3
Pop 1
Pop 4
Scenario 12
(Warning ! Time is not to scale.)
NA
N1
N2
N3
N4
N5
t3
t2
tg
t1
0
r2
1-r2
r1
1-r1
Sa 2
Sa 1
Sa 3
Sa 4
Pop 2
Pop 1
Pop 3
Pop 4

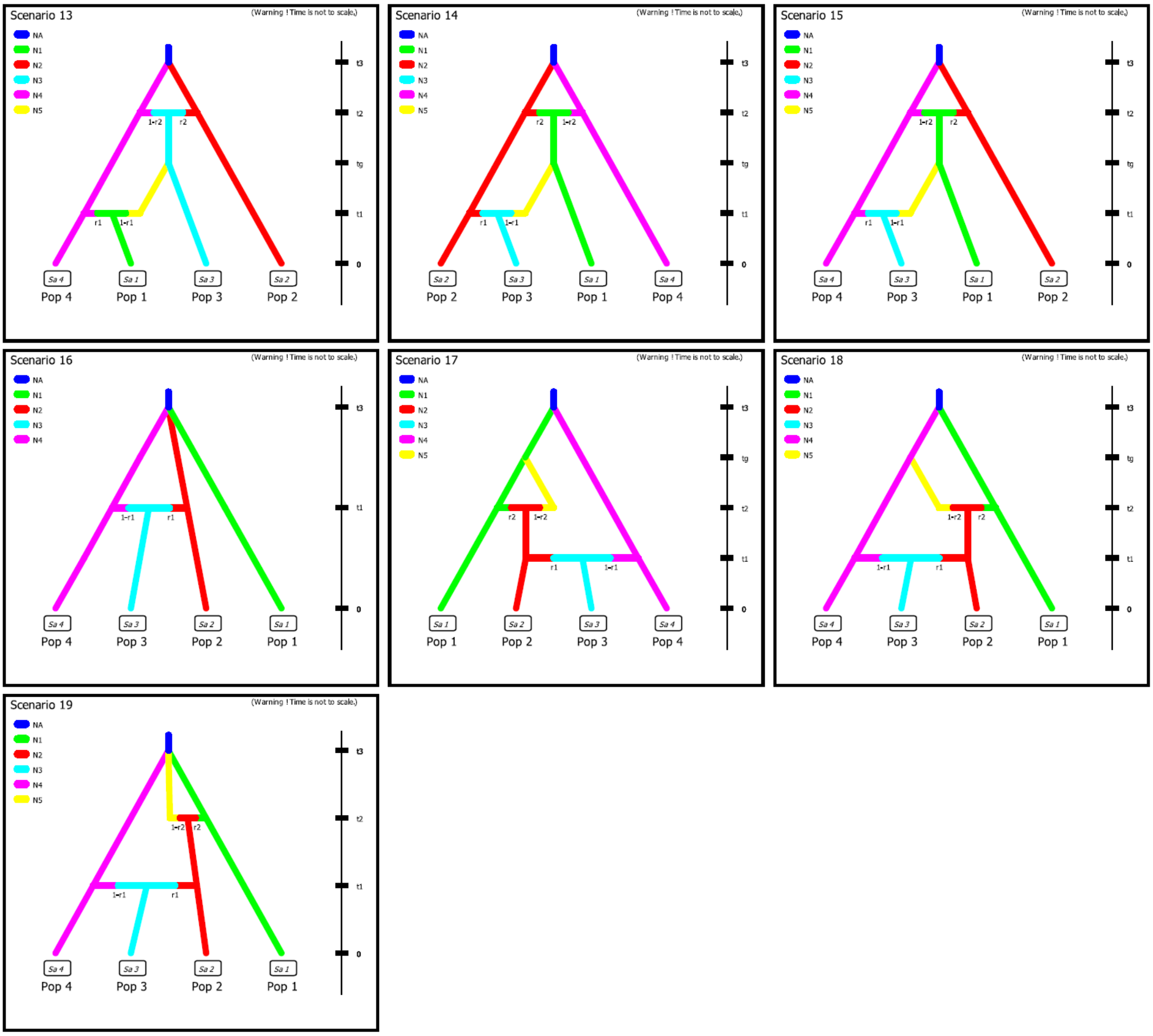

**Figure S3.** Scenarios tested in DIYABC-RF analysis: 19 possible scenarios for the origin of four extant populations (Pop 1 = *islandica*, Pop 2 = *limosa* W, Pop 3 = *bohaii*, Pop 4 = *melanuroides* C). Note that Scenarios 12–15 and 17–19 infer a ‘ghost’ (non-extant or unsampled) population. The best-supported scenarios were 18 and 19, as inferred by the proportion of Random Forest classification votes (see Table S4).

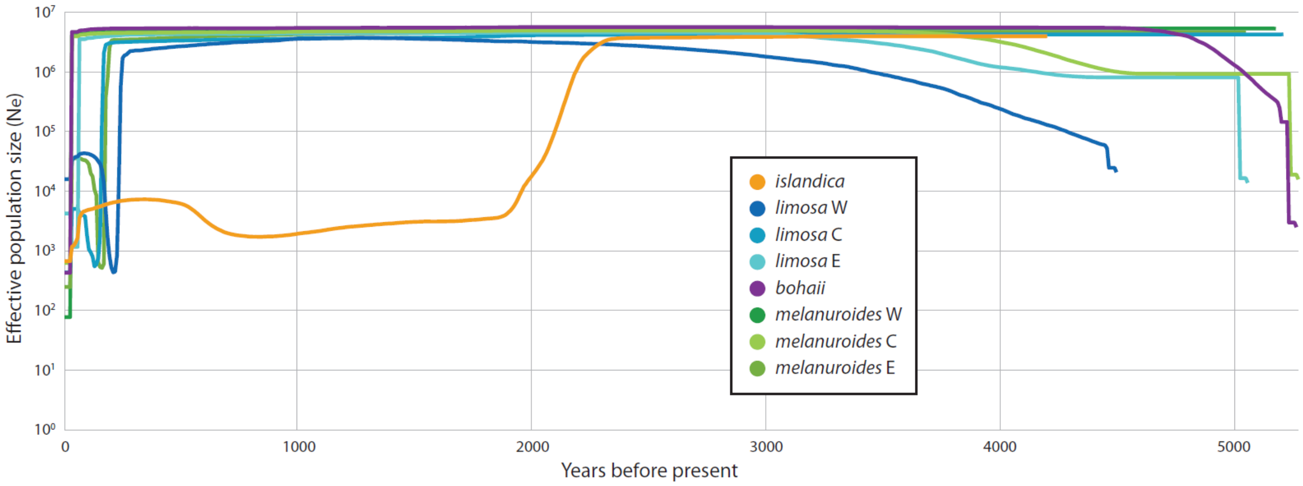

**Figure S4.** Recent changes in effective population size ($N_e$), over time according to *GONE*. Colored lines indicate population. The *y*-axis is log10-scaled.

**Table S1.** Sampling details for global Black-tailed Godwit populations. *n* Initial = samples sequenced for *de novo* SNP discovery. *n* Final = samples included in analyses after data filtering. Population reflects presumed membership in eight *a priori* breeding populations.

| Population | Sampling location | Country | Lat (°N) | Lon (°E) | Month(s) | Year(s) | Type[1] | Storage[2] | Source[3] | *n* Initial | *n* Final |
|---|---|---|---|---|---|---|---|---|---|---|---|
| *islandica* | Árnessýsla | Iceland | 63.9 | -21.2 | Jun–Jul | 2013–2015 | B | LE | 1 | 30 | 28 |
| *limosa* West | Vendée | France | 46.9 | -2.1 | May | 2012 | B | LE | 2 | 7 | 6 |
| | Friesland | Netherlands | 53.1 | 5.6 | May–Jul | 2014 | B | LE | 3 | 21 | 18 |
| *limosa* Central | Gotland | Sweden | 57.0 | 18.4 | unk. | 1996–1998 | B | LE | 4 | 10 | 10 |
| | Saaremaa | Estonia | 58.8 | 23.2 | unk. | unk. | B | LE | 4 | 1 | 1 |
| | Turov | Belarus | 53.1 | 27.7 | Jun | 2008 | B | OE | 5 | 1 | 0 |
| | Turov | Belarus | 53.1 | 27.7 | Jun | 2011 | B | LE | 5 | 1 | 1 |
| | Moscow | Russia | 55.5 | 37.5 | unk. | 1992 | B | LE | 4 | 2 | 1 |
| *limosa* East | Kostanay Region | Kazakhstan | 53 | 63 | unk. | 1992–1993 | B | LE | 4 | 10 | 9 |
| | Altai | Russia | 53.3 | 79.3 | May | 2007 | B | OE | 5 | 2 | 1 |
| | Khanty-Mansi | Russia | 59.9 | 74.4 | unk. | 1994 | B | LE | 4 | 6 | 4 |
| | Novosibirsk | Russia | 55.1 | 84.0 | unk. | 1992–1992 | B | LE | 4 | 7 | 7 |
| | Orenberg | Russia | 51.0 | 60.4 | May | 2007 | B | OE | 5 | 1 | 1 |
| *bohaii* | Red River Delta | Vietnam | 20.2 | 106.5 | Dec | 1996 | N | LE | 6 | 6 | 5 |
| Unk. *bohaii*/*melanuroides* | Selenga River Delta | Russia | 52.3 | 106.5 | unk. | 1994 | B | LE | 4 | 2 | 2 |
| | Selenga River Delta | Russia | 52.2 | 106.5 | Jul | 2002 | B | OE | 7 | 3 | 2 |
| *melanuroides* West | Zabaykalsky | Russia | 50.3 | 115.1 | Jul | 2005 | B | OE | 8 | 5 | 5 |
| *melanuroides* Central | Primorsky | Russia | 42.4 | 130.3 | Jun | 2004 | B | OE | 5 | 1 | 0 |
| | Khabarovsk | Russia | 51.4 | 136.6 | Jun | 1993 | B | OE | 7 | 6 | 6 |
| | Sakhalin Island | Russia | 52.6 | 143.3 | Jun–Jul | 2008–2010 | B | OE | 5 | 4 | 2 |

| | | | | | | | | | | | |
|---|---|---|---|---|---|---|---|---|---|---|---|
| | Sakhalin Island | Russia | 52.6 | 143.3 | Jul | 2003 | B | OE | 7 | 1 | 0 |
| *melanuroides* East | Magadan | Russia | 60.1 | 149.0 | Jun | 1993 | B | OE | 7 | 1 | 1 |
| Unk. *melanuroides* | Roebuck Bay | Australia | -18.0 | 122.2 | Jul–Nov | 2013 | N | LE | 3 | 21 | 19 |
| | | | | | | | | | | **149** | **129** |

| | |
|---|---|
| [1]B | Captured or collected at known breeding area |
| N | Captured at non-breeding site and assigned to breeding area based on known population movements |
| [2]LE | Blood from live capture stored in 95% ethanol |
| OE | Organ tissue from collected specimen stored in 95% ethanol |
| [3]1 | University of East Anglia, UK; University of Aveiro, Portugal; University of Iceland, Iceland |
| 2 | Ligue de protection des oiseaux Vendée, France |
| 3 | Groningen Institute for Evolutionary Life Sciences, University of Groningen, The Netherlands |
| 4 | Höglund et al. 2009 Journal of Ornithology |
| 5 | Zoological Museum, Moscow Lomonosov State University, Russia |
| 6 | Royal Ontario Museum, University of Toronto, Canada |
| 7 | Burke Museum, University of Washington, USA |
| 8 | Yale Peabody Museum, Yale University, USA |

**Table S2.** Prior distribution for each parameter of the models used the DIYABC-RF analyses. N = effective population size, A = admixture rate, T = time (in generations) of population split or admixture. UN: Uniform prior distribution range. See Figure S3 for parameter specifics.

| Parameter | Type | Prior distribution | Min | Max |
|:---:|:---:|:---:|---:|---:|
| N1 | N | UN | 10 | 100,000 |
| N2 | N | UN | 10 | 100,000 |
| N2b | N | UN | 10 | 100,000 |
| N3 | N | UN | 10 | 100,000 |
| N3b | N | UN | 10 | 100,000 |
| N4 | N | UN | 10 | 100,000 |
| N4b | N | UN | 10 | 100,000 |
| N5 | N | UN | 10 | 100,000 |
| NA | N | UN | 10 | 1,000,000 |
| r1 | A | UN | 0.05 | 0.95 |
| r2 | A | UN | 0.05 | 0.95 |
| t1 | T | UN | 1 | 10,000 |
| t2 | T | UN | 10 | 30,000 |
| t3 | T | UN | 10 | 50,000 |
| tg | T | UN | 10 | 30,000 |
| tg2 | T | UN | 10 | 30,000 |
| Logic condition: t2>t1; t3>t2; t3>t1; tg>t1; tg<t2; tg<t3; tg2>t1; tg2>t2; tg2<t3 (DRAW UNTIL) | | | | |

**Table S3.** Vector of summary statistics describing SNP genetic variation used in the DIYABC-RF analyses. [m|v] suffix indicates that the mean and variance (v suffix) over loci values are computed for the summary statistics.

| | |
| --- | --- |
| $\mathrm{ML}_i$ | Proportion of monomorphic loci for each population (*i*), as well as for each pair, triplet and quadruplet of populations. |
| $\mathrm{HW}_{[m\vert v]}$ and $\mathrm{HB}_{[m\vert v]}$ | Heterozygosity within population and between pairs of populations (Hivert et al., 2018). |
| $FST_{[m\vert v]}$ | $F_{ST}$-related statistics for each population (i.e., population-specific $F_{ST}$; Weir & Goudet, 2017), for each pair, triplet, quadruplet and overall populations (when the dataset includes more than four populations) (Hivert et al., 2018). |
| $f3_{[m\vert v]}$ and $f4_{[m\vert v]}$ | Patterson’s allele sharing *f-statistics* for each triplet ($f_3$-statistics) and quadruplet ($f_4$-statistics) of populations (Patterson et al., 2012). |
| $\mathrm{Nei}_{[m\vert v]}$ | Nei’s (1972) distance for each pair of populations |
| $\mathrm{AML}_{[m\vert v]}$ | Maximum likelihood coefficient of admixture computed for each triplet of populations (adapted from Choisy et al., 2004). |

**Table S4.** DIYABC-RF classification vote counts for 19 tested scenarios, based on 10 independent replicates of the model choice procedure, each with 2,000 Random Forest decision trees.

| **Repl.** | **Scen. 1** | **2** | **3** | **4** | **5** | **6** | **7** | **8** | **9** | **10** | **11** | **12** | **13** | **14** | **15** | **16** | **17** | **18** | **19** | **Selected scenario** | **Post. prob.** | **Prior error rate** |
|---|---|---|---|---|---|---|---|---|---|---|---|---|---|---|---|---|---|---|---|---|---|---|
| 1 | 46 | 1 | 0 | 1 | 163 | 19 | 85 | 9 | 31 | 11 | 2 | 14 | 3 | 4 | 11 | 109 | 47 | 216 | 228 | **19** | **0.47** | 19.92% |
| 2 | 34 | 2 | 0 | 1 | 187 | 23 | 68 | 11 | 36 | 14 | 3 | 16 | 2 | 3 | 8 | 102 | 36 | 241 | 213 | **18** | **0.47** | 19.93% |
| 3 | 35 | 1 | 2 | 3 | 179 | 26 | 87 | 3 | 23 | 13 | 1 | 14 | 2 | 4 | 8 | 120 | 47 | 248 | 184 | **18** | **0.45** | 19.91% |
| 4 | 52 | 1 | 3 | 1 | 170 | 16 | 82 | 4 | 32 | 16 | 1 | 12 | 5 | 3 | 12 | 122 | 50 | 212 | 206 | **18** | **0.46** | 19.93% |
| 5 | 47 | 2 | 2 | 0 | 195 | 22 | 80 | 7 | 28 | 13 | 2 | 10 | 0 | 2 | 7 | 112 | 34 | 223 | 214 | **18** | **0.49** | 19.97% |
| 6 | 37 | 1 | 1 | 2 | 192 | 16 | 78 | 9 | 30 | 16 | 3 | 20 | 2 | 4 | 5 | 131 | 49 | 214 | 190 | **18** | **0.47** | 19.90% |
| 7 | 47 | 1 | 1 | 3 | 177 | 24 | 84 | 6 | 37 | 7 | 1 | 17 | 0 | 0 | 9 | 119 | 34 | 226 | 207 | **18** | **0.45** | 19.97% |
| 8 | 41 | 1 | 1 | 5 | 180 | 22 | 66 | 9 | 34 | 11 | 1 | 16 | 1 | 3 | 7 | 103 | 32 | 245 | 222 | **18** | **0.45** | 19.91% |
| 9 | 45 | 3 | 0 | 4 | 162 | 22 | 86 | 6 | 36 | 13 | 0 | 13 | 3 | 4 | 9 | 123 | 44 | 224 | 203 | **18** | **0.46** | 19.90% |
| 10 | 33 | 1 | 0 | 2 | 181 | 15 | 76 | 9 | 32 | 10 | 0 | 13 | 0 | 1 | 4 | 113 | 50 | 239 | 221 | **18** | **0.44** | 19.92% |
| **Mean** | 41.7 | 1.4 | 1 | 2.2 | 179 | 20.5 | 79.2 | 7.3 | 31.9 | 12.4 | 1.4 | 14.5 | 1.8 | 2.8 | 8 | 115 | 42.3 | 229 | 209 | | **0.46** | **19.93%** |
| SD | 6.6 | 0.7 | 1.1 | 1.5 | 11.2 | 3.8 | 7.3 | 2.5 | 4.3 | 2.8 | 1.1 | 2.8 | 1.6 | 1.4 | 2.4 | 9.3 | 7.4 | 13.4 | 13.9 | | 0.02 | 0.03% |
| Min | 33 | 1 | 0 | 0 | 162 | 15 | 66 | 3 | 23 | 7 | 0 | 10 | 0 | 0 | 4 | 102 | 32 | 212 | 184 | | 0.44 | 19.90% |
| Max | 52 | 3 | 3 | 5 | 195 | 26 | 87 | 11 | 37 | 16 | 3 | 20 | 5 | 4 | 12 | 131 | 50 | 248 | 228 | | 0.49 | 19.97% |

**Table S5.** Confusion matrix for RF model choice in the DIYABC-RF analysis, reporting the average and proportions for 20,000 simulations repeated 10 times under each model, and (right column) the average class-specific prediction error-rates.

| Scenario | 1 | 2 | 3 | 4 | 5 | 6 | 7 | 8 | 9 | 10 | 11 | 12 | 13 | 14 | 15 | 16 | 17 | 18 | 19 | Class error |
|---|---|---|---|---|---|---|---|---|---|---|---|---|---|---|---|---|---|---|---|---|
| **Predicted 1** | 97% | 0% | 0% | 0% | 2% | 0% | 0% | 0% | 1% | 2% | 0% | 2% | 0% | 0% | 0% | 0% | 2% | 1% | 1% | 9.3% |
| **Predicted 2** | 0% | 96% | 0% | 0% | 0% | 2% | 0% | 0% | 0% | 0% | 2% | 0% | 0% | 2% | 0% | 0% | 0% | 0% | 0% | 6.1% |
| **Predicted 3** | 0% | 0% | 92% | 0% | 0% | 0% | 0% | 10% | 0% | 0% | 0% | 0% | 1% | 0% | 1% | 0% | 0% | 0% | 0% | 12.0% |
| **Predicted 4** | 0% | 0% | 0% | 99% | 0% | 0% | 0% | 0% | 0% | 0% | 0% | 0% | 0% | 0% | 0% | 0% | 0% | 0% | 0% | 0.6% |
| **Predicted 5** | 0% | 0% | 0% | 0% | 36% | 0% | 0% | 0% | 1% | 0% | 0% | 1% | 0% | 0% | 0% | 0% | 16% | 2% | 6% | 42.1% |
| **Predicted 6** | 0% | 0% | 0% | 0% | 0% | 85% | 0% | 1% | 0% | 0% | 0% | 0% | 2% | 1% | 0% | 1% | 0% | 0% | 0% | 6.1% |
| **Predicted 7** | 0% | 0% | 0% | 0% | 0% | 0% | 88% | 0% | 0% | 0% | 0% | 0% | 0% | 0% | 0% | 1% | 0% | 6% | 0% | 7.2% |
| **Predicted 8** | 0% | 0% | 7% | 0% | 0% | 0% | 0% | 86% | 2% | 0% | 1% | 1% | 1% | 1% | 1% | 0% | 0% | 0% | 0% | 15.8% |
| **Predicted 9** | 0% | 0% | 0% | 0% | 0% | 0% | 0% | 0% | 60% | 5% | 0% | 23% | 0% | 0% | 3% | 0% | 0% | 0% | 0% | 34.8% |
| **Predicted 10** | 0% | 0% | 0% | 0% | 0% | 0% | 0% | 0% | 9% | 84% | 0% | 6% | 0% | 0% | 1% | 0% | 0% | 0% | 0% | 15.6% |
| **Predicted 11** | 0% | 0% | 0% | 0% | 0% | 0% | 0% | 0% | 0% | 0% | 87% | 0% | 7% | 1% | 0% | 0% | 0% | 0% | 0% | 8.3% |
| **Predicted 12** | 1% | 0% | 0% | 0% | 0% | 0% | 0% | 0% | 20% | 4% | 0% | 63% | 0% | 0% | 3% | 0% | 0% | 0% | 0% | 33.0% |
| **Predicted 13** | 0% | 1% | 0% | 0% | 0% | 1% | 0% | 0% | 0% | 0% | 7% | 0% | 86% | 4% | 0% | 0% | 0% | 0% | 0% | 12.6% |
| **Predicted 14** | 0% | 2% | 0% | 0% | 1% | 1% | 0% | 0% | 0% | 0% | 3% | 0% | 4% | 91% | 0% | 0% | 1% | 0% | 1% | 11.6% |
| **Predicted 15** | 1% | 0% | 0% | 0% | 1% | 1% | 0% | 0% | 4% | 3% | 0% | 3% | 0% | 0% | 90% | 0% | 1% | 0% | 1% | 14.8% |
| **Predicted 16** | 0% | 1% | 0% | 0% | 7% | 10% | 10% | 1% | 0% | 0% | 0% | 0% | 0% | 0% | 0% | 93% | 2% | 5% | 18% | 37.7% |
| **Predicted 17** | 0% | 0% | 0% | 0% | 30% | 0% | 0% | 0% | 1% | 0% | 0% | 1% | 0% | 0% | 0% | 0% | 62% | 6% | 15% | 46.5% |
| **Predicted 18** | 0% | 0% | 0% | 0% | 1% | 0% | 1% | 0% | 0% | 0% | 0% | 0% | 0% | 0% | 0% | 1% | 2% | 71% | 5% | 12.6% |
| **Predicted 19** | 0% | 0% | 0% | 0% | 20% | 0% | 0% | 0% | 1% | 0% | 0% | 0% | 0% | 0% | 0% | 2% | 15% | 8% | 53% | 48.0% |

**Table S6.** DIYABC-RF classification vote counts when considering only the top two scenarios (18 and 19), based on 10 independent replicates of the model choice procedure, each with 2,000 Random Forest decision trees.

| Replicate | Scenario 18 | Scenario 19 | Selected scenario | Posterior probability | Prior error rate |
| --- | --- | --- | --- | --- | --- |
| 1 | 497 | 503 | 19 | 0.53 | 8.02% |
| 2 | 498 | 502 | 19 | 0.54 | 8.03% |
| 3 | 492 | 508 | 19 | 0.53 | 8.04% |
| 4 | 492 | 508 | 19 | 0.52 | 8.02% |
| 5 | 480 | 520 | 19 | 0.56 | 8.00% |
| 6 | 486 | 514 | 19 | 0.57 | 8.03% |
| 7 | 495 | 505 | 19 | 0.50 | 8.00% |
| 8 | 496 | 504 | 19 | 0.59 | 8.01% |
| 9 | 496 | 504 | 19 | 0.55 | 8.04% |
| 10 | 494 | 506 | 19 | 0.55 | 8.03% |

**Table S7.** Posterior distribution for each parameter of the best-fitted model (scenario 19) in the DIYABC-RF analysis (Figures 5 and S3), based on a training reference table of 100,000 simulations and 2,000 RF decision trees. See Figure S3 and Table S2 for parameter specifics.

| Parameter | Mean | Median | Quantile 0.05 | Quantile 0.95 |
|---|---|---|---|---|
| ***N1*** | 26088 | 24845 | 5956 | 51667 |
| ***N2*** | 61752 | 66277 | 19664 | 98168 |
| ***N3*** | 61813 | 66131 | 16707 | 95138 |
| ***N4*** | 61417 | 63513 | 20927 | 96406 |
| ***N5*** | 52856 | 50270 | 8529 | 98521 |
| ***NA*** | 642422 | 657309 | 216405 | 985745 |
| ***r1*** | 47% | 49% | 20% | 59% |
| ***r2*** | 56% | 57% | 17% | 93% |
| ***t1*** | 1911 | 1788 | 259 | 3983 |
| ***t2*** | 1952 | 1571 | 341 | 4975 |
| ***t3*** | 6300 | 6183 | 1635 | 11635 |
| **Time converted from generations to years assuming 8 yr per generation** | | | | |
| ***t1yr*** | 15290 | 14304 | 2072 | 31864 |
| ***t2yr*** | 15616 | 12568 | 2725 | 39804 |
| ***t3yr*** | 50404 | 49462 | 13083 | 93082 |
